# Characterizing physiological responses to the Repeated Multimodal Stress Task across repeated exposures

**DOI:** 10.64898/2026.11.26.769507

**Authors:** Sabrina Rodrigues, Clément Menuet, Victor Michel, Christian Gestreau, Sophie Chen, Aurélie Bidet-Caulet, Amandine Fernandez, François Féron, Agnès Trébuchon

**Author notes:** Corresponding author: Sabrina Rodrigues.

## Abstract

The Repeated Multimodal Stress Task (RMST) was developed as a brief, repeatable challenge for longitudinal and single-case experimental designs. It is a 5-min multimodal psychosocial stress task combining cognitive, emotional, visual, and auditory stressors. We characterized physiological responses to the RMST and their evolution across repeated exposures. Twenty healthy adults completed 5 – 7 sessions at two-week intervals. Cardiac, respiratory, and electrodermal metrics were analyzed using mixed-effects and generalized linear models. Relative to rest, stress was associated with significantly higher mean heart rate (HR) (*p_phase_* < 0.001), mean respiratory rate (RespR; *p_phase_* < 0.001) and most electrodermal metrics (*p_phase_* < 0.05). Mean HR and mean RespR showed an attenuation of the Stress –Rest difference across sessions (*p_phase—session_* < 0.05 and *β* < 0) whereas no significant phase x session interactions were detected for all electrodermal metrics across sessions (all *p_phase—session_* > 0.05). During Stress, significant decreases across sessions were observed for the standard deviation of normal-to-normal intervals (SDNN; *β* = –2.43, *p* = 0.021), mean RespR (β = −0.214, *p* = 0.035), phasic AUC (β = −822.76, *p* = 0.0352), and mean skin conductance level (SCL; β = −481.623, *p* = 0.0499). No physiological metric increased significantly across sessions during Stress or Rest, providing no evidence of sensitization or anticipation according to the predefined criteria. Inter– and intra-individual variability was metric– and condition-dependent. The RMST elicited measure-specific physiological responses across repeated exposures, with respiratory reactivity remaining detectable despite attenuation. These initial findings suggest that the RMST may provide a suitable repeated stress task for studying physiological stress responses in longitudinal and single-case experimental designs.

**Impact Statement:** Stress is a major public health concern with chronic physiological adaptation that may impair both physical and mental health. The Repeated Multimodal Stress Task (RMST), a brief five-minutes challenge, elicited measure-specific physiological responses across exposures, with no evidence of anticipation or sensitization and limited, measure-specific habituation. These initial findings support the potential of RMST for longitudinal and single-case experimental designs.

## Introduction

Nowadays, stress is a major public concern due to chronic activation of physiological adaptation mechanisms which increases allostasis and may impair both physical and mental health (McEwen & Akil, 2020; O’Connor et al., 2021). The stress response varies widely across individuals depending on life experiences, environmental factors and the characteristics of stressors (McEwen, 2018; McEwen & Akil, 2020; O’Connor et al., 2021; Slavich, 2020; Smith & Wesselbaum, 2025). Stress is commonly studied in the laboratory using standardized paradigms (Table 1) to assess physiological stress reactivity, defined as the change in stress marker levels in response to a stressor, relatively to a resting period (Linden et al., 1997). These paradigms can assess stress reactivity through respiratory rate (RespR), heart rate (HR), heart rate variability (HRV), respiratory heart rate variability (RespHRV), electrodermal activity (EDA), and salivary alpha-amylase (sAA), alongside hypothalamic–pituitary–adrenal (HPA)-axis activity, most commonly indexed by cortisol responses (Ali & Nater, 2020; Boucsein et al., 2012; Campbell & Wisco, 2021; Dickerson & Kemeny, 2004; Laborde et al., 2017; Menuet et al., 2025; O’Connor et al., 2021). Depending on the measured outcome, stress reactivity can be reflected by an increase (e.g., HR, EDA, sAA, cortisol) or a decrease (e.g., RespHRV) of the parameters analyzed.

**Table 1:** Overview of laboratory stress-induction paradigms. The column “Main outcomes assessed in the cited studies” summarizes the main physiological, endocrine, behavioral, and subjective outcomes reported in the cited articles, including the direction of change when available. “Repeated exposure” indicates whether the cited studies tested the paradigm across multiple sessions and, when applicable, summarizes the spacing and main retest findings. “Duration / exposure time” refers to the active task/protocol and exclude preparation, recovery, and biological sampling unless otherwise specified. HR = heart rate; HRV = heart-rate variability; BP = blood pressure; SBP = systolic blood pressure; DBP = diastolic blood pressure; IBI = interbeat interval; RR = RR interval; EDA = electrodermal activity; SCL = skin conductance level; SCR = skin conductance response; EMG = electromyography; HPA = hypothalamic–pituitary–adrenal axis; ACTH = adrenocorticotropic hormone; SNS = sympathetic nervous system; sAA = salivary alpha-amylase; RespHRV = Respiratory Heart Rate Variability; RespR = respiratory rate; RMSSD = root mean square of successive differences; HF-HRV = high-frequency heart-rate variability; LF/HF = low-frequency/high-frequency ratio.

| **Paradigm** | **Full name** | **Stressor type** | **Main outcomes** | **Repeated exposure** | **Details** | **Duration<br>Exposure time** | **References** |
|---|---|---|---|---|---|---|---|
| 35% CO_2_ | 35% carbon dioxide inhalation challenge | Physical | ↑ anxiety/panic, ventilation, SBP, noradrenaline, cortisol<br>↓ transient HR | Yes | Two inhalations one week apart: good test–retest reliability for subjective anxiety and panic symptoms | A few seconds | Verburg et al., 1998; Vickers et al., 2012 |
| CPT | Cold Pressor Test | Physical | ↑ BP, HR and perceived pain/stress<br>Variable and study-dependant cortisol and sAA responses | No |  | Up to 3 min, depending on tolerance and protocol | Hines & Brown, 1932; Skoluda et al., 2015 |
| CPT + PASAT | Cold Pressor Test combined with the Paced Auditory Serial Addition Test | Hybrid: physical + psychosocial | ↑ HR and BP<br>↓ cortisol and subjective stress at retest | Yes | Two exposures one week apart | ≈ 3 min | Bachmann et al., 2019 |
| DEX/CRH | Dexamethasone–Corticotropin-Releasing Hormone test | Chemical | ↑ plasma/serum ACTH and cortisol after CRH challenge, especially after dexamethasone pretreatment in dysregulated HPA-axis profiles | No |  | ≈1–2 h testing (+ overnight pretreatment) | Heuser et al., 1994 |
| Ergometer | Ergometer exercise stress task | Physical | ↑ HR, perceived stress and sAA Cortisol response weaker or more variable than during TSST<br>BP study-dependent | No |  | ≈ 8 min | Skoluda et al., 2015 |
| iMAST | Imaging Maastricht Acute Stress Test | Hybrid: physical + psychosocial | ↑ perceived stress, sAA, and salivary cortisol | No |  | ≈ 10 min | Quaedflieg et al., 2013 |
| MAST | Maastricht Acute Stress Test | Hybrid: physical + psychosocial | ↑ SBP/DBP, sAA, salivary cortisol, perceived stress and HR/pulse rate | Yes | Three exposures: three weeks, then one month later | ≈ 10 min | (Maeda, 2022; Quaedflieg et al., 2017; Shilton et al., 2017; Smeets et al., 2012) |
| MIST | Montreal Imaging Stress Task | Psychosocial | ↑ salivary cortisol (Dedovic *et al*.), HR, SCR/EDA, and perceived stress<br>Heterogeneous cortisol response (Wheelock *et al.)* | No |  | ≈ 30 min | Dedovic et al., 2005; Wheelock et al., 2016 |
| MMST | Mannheim Multicomponent Stress Test | Psychosocial | ↑ HR, EDA, salivary cortisol and perceived stress | No |  | ≈ 5 min | Reinhardt et al., 2012 |
| NPU-threat | No-, Predictable-, and Unpredictable-threat test | Physical | ↑ SCL/SCR, HR, finger pulse response, retrospective fear/anxiety depending on condition, and startle-reflex EMG during threat, especially unpredictable threat | No |  | ≈ 35 min | Grillon et al., 2004; Schmitz & Grillon, 2012 |
| PASAT | Paced Auditory Serial Addition Test | Psychosocial | ↑ HR, SBP/DBP, self-reported stress, difficulty and annoyance<br>↓ mean RR, HF-HRV at faster rates, and correct responses as pacing rate increases | No | Strong practice effects | ≈5–15 min, depending on version | Mathias et al., 2004; Sampson, 1958; Tanosoto et al., 2015; Tombaugh, 2006 |
| rMIST | Repeated Montreal Imaging Stress Task | Psychosocial | ↑ perceived stress, negative affect, HR and salivary cortisol during stress<br>↓ RMSSD-HRV | Yes | Two exposures one week apart | ≈15–30 min per session | De Calheiros Velozo et al., 2021 |
| SECPT | Socially Evaluated Cold Pressor Test | Hybrid: physical + psychosocial | ↑ salivary cortisol, SBP/DBP and subjective pain/stress | No |  | Up to 3 min | Schwabe et al., 2008; Schwabe & Schächinger, 2018 |
| SECPT-G | Socially Evaluated Cold Pressor Test for Groups | Hybrid: physical + psychosocial | ↑ SBP/DBP, HR, salivary cortisol and subjective stress across repetition | Yes | Three group exposures on consecutive days, 24h apart | Up to 3 min per exposure | Minkley et al., 2014; Becker et al., 2019 |
| SSST | Sing-a-Song Stress Test | Psychosocial | ↑ HR, EDA<br>↓ RMSSD<br>↔ RespHRV (derived respiratory signal) | No |  | ≈11 min | (Brouwer & Hogervorst, 2014; Maeda, 2022; van der Mee et al., 2020) |
| TMCT | Trier Mental Challenge Test | Psychosocial | ↑ salivary cortisol during the challenge<br>↓ performance as time pressure and difficulty increase | Yes | One-week retest<br>Partial cortisol habituation at retest | ≈20 min | C. Kirschbaum et al., 1991 |
| TSST | Trier Social Stress Test | Psychosocial | ↑ ACTH, salivary/plasma cortisol, GH, prolactin, HR and subjective stress<br>sAA often ↑ and HRV often ↓ in later variants<br>↔ RSA (a pooled analysis, Seddon *et al.*) | Yes | Three exposures one week apart<br>Cortisol and ACTH may habituate across repetitions | ≈20 min | C. Kirschbaum et al., 1993; Wüst et al., 2005 ; Seddon *et al.* 2020 |
| TSST-G | Trier Social Stress Test for Groups | Psychosocial | ↑ cortisol, HR, and perceived stress.<br>Repeated exposure: robust HR and HRV response.<br>↑ sAA in a specific condition. | Yes | Two exposures ten weeks apart | ≈30 min | von Dawans et al., 2011; Boesch et al., 2014 |
| TSST-VR | Virtual Reality Trier Social Stress Test | Psychosocial | ↑ cortisol, sAA, HR, EDA/SCL and perceived stress.<br>↑ anxiety in some studies<br>↓ interbeat interval and HRV or vary depending on protocol | No |  | ≈15 min | Zimmer et al., 2019; Fallon et al., 2021 |
| VR stress paradigms | Virtual reality stress paradigms | Psychosocial | Martens: ↑ pulse, skin conductance, perceived stress/anxiety and cortisol; ↔ BP and sAA trend only; HRV changes opposite to expected.<br>Rodrigues/IMVEST: ↑ cortisol, HR, respiration rate and SCR; ↓ parasympathetic HRV indices mainly in later stress blocks. | No |  | ≈10 min | Martens et al., 2019; Rodrigues et al., 2021 |

Physical or chemical stress induction paradigms (e.g., cold pressor test, No-, Predictable-, and Unpredictable-threat test (NPU-threat test), 35% CO_2_ inhalation, Dexamethasone/Corticotropin-Releasing Hormone (DEX/CRH) challenge, ergometer) primarily elicit an Autonomic Nervous System (ANS) response, leading to an increase in HR, blood pressure (BP), EDA, and RespR, whilst activation of the HPA axis, reflected by cortisol responses, is more variable (Grillon et al., 2004; Heuser et al., 1994; Hines & Brown, 1932; Schmitz & Grillon, 2012; Schwabe et al., 2008; Skoluda et al., 2015; Verburg et al., 1998; Vickers et al., 2012). Although these tests are non-invasive, they remain highly aversive, require rigorous safety procedures and are less representative of the psychosocial stressors commonly experienced in Western societies. Psychological or psychosocial paradigms, including the Trier Social Stress Test (TSST), the most commonly used paradigm, and alternatives such as the Paced Auditory Serial Addition Test (PASAT), the Trier Mental Challenge Test (TMCT), the Montreal Imaging Stress Task (MIST), the repeated MIST (rMIST), the Mannheim Multicomponent Stress Test (MMST) and the Sing-a-Song Stress Test (SSST) engage the HPA axis and the ANS to varying degrees (Brouwer & Hogervorst, 2014; De Calheiros Velozo et al., 2021; Dedovic et al., 2005; Gronwall, 1977; Kirschbaum et al., 1991, 1993; Reinhardt et al., 2012; Seddon et al., 2020; Tombaugh, 2006; van der Mee et al., 2020; Wheelock et al., 2016). The group version of the TSST (TSST-G) reduces logistical constraints whilst maintaining robust responses (Von Dawans et al., 2011). A virtual reality version (TSST-VR), which is easier to implement, elicits a HPA axis activation comparable to the *in vivo* TSST, although with a more heterogeneous ANS response (Fallon et al., 2021; Zimmer et al., 2019). Other virtual reality paradigms enable immersive and multimodal stress induction with adaptive difficulty, strict control of experimental conditions and reduced logistical demands, producing ANS responses—and to a lesser extent HPA responses—comparable to those of *in vivo* paradigms (Martens et al., 2019; Rodrigues et al., 2021). Hybrid paradigms combining physical and psychosocial stressors – such as the Socially Evaluated Cold Pressor Test (SECPT), the Maastricht Acute Stress Test (MAST), and their variants – rapidly activate both the ANS and the HPA axis (Bachmann et al., 2019; Becker et al., 2019; Minkley et al., 2014; Quaedflieg et al., 2013; Schwabe et al., 2008; Schwabe & Schächinger, 2018; Shilton et al., 2017; Smeets et al., 2012). It is well established that substantial inter– and intra-individual variability characterizes psychosocial markers such as HRV, making within-subject protocols more appropriate than between-subject designs for studying these measures (Laborde et al., 2017). Single-case experimental designs (SCED) are a specific class of longitudinal within-subject protocols that allow each participant to serve as their own control, notably through the repeated collection of measurements over time, with at least 3 measurements per phase (Krasny-Pacini, 2023). Thus, repeated exposures to stress are necessary to properly study the stress response. Repeated stress exposure can elicit anticipation, habituation or sensitization. Anticipation refers to elevated physiological responses before stress exposure, that-is-to-say during the resting phase and across repeated stress exposure. Habituation refers to a reduction in the magnitude of the stress response, whereas sensitization refers to an increase in the magnitude of the stress response across repetitions (Barthel et al., 2025; De Calheiros Velozo et al., 2021; Dickerson & Kemeny, 2004).

Several protocols (TSST/TSST-G, SECPT-G, MAST, rMIST, CPT+PASAT) have been tested in repeated-exposure designs involving two to three exposures spaced from 24 hours to 10 weeks. Across repeated exposures, cortisol responses tend to decrease, whereas autonomic markers show more heterogeneous patterns depending on the task. The TSST (3 exposures, 1 week apart) reveals three salivary cortisol response profiles: no-change, habituation, and sensitization (Wüst et al., 2005). The TSST-G (2 exposures, 10 weeks apart) elicited repeated autonomic responses, but between-session patterns depended on the modified second-session protocol: sAA reactivity remained stable in the defensive-speech condition but decreased in the presentation condition, while HR and HRV responses showed condition-specific changes. Salivary cortisol was not assessed (Boesch et al., 2014). The rMIST (2 exposures, 1-week interval) shows limited cortisol anticipation and habituation, with no significant changes in comparable autonomic markers (De Calheiros Velozo et al., 2021). The MAST (3 exposures, 3-week interval) shows no evidence of cortisol or sAA habituation or sensitization (Quaedflieg et al., 2017). The CPT+PASAT shows cortisol habituation with stable autonomic responses across sessions (Bachmann et al., 2019). In the SECPT-G (3 exposures spaced 24 hours interval), habituation of HR is observed, along with a tendency towards a decrease of the cortisol response and an anticipatory rise on Day 3 (Minkley et al., 2014).

To date, given the documented retest effects and repetition constraints, the previously presented protocols present limitations for repeated use in SCED designs. We therefore propose a new task specifically designed to meet the repetition requirements of longitudinal protocols, called the Repeated Multimodal Stress Test (RMST).

Furthermore, while most stress paradigms focus on HR, HRV, and EDA, respiratory parameters such as RespR, as well as RespHRV in the temporal domain, are less systematically assessed. RespHRV reflects modulation of heart rate by respiration with a predominant central and vagally-mediated contribution (Menuet et al., 2025) and complements traditional HRV metrics by isolating the respiratory component of cardiac autonomic control. Also, RespR, though influenced by metabolic factors, provides insights into emotional and non-autonomic neural circuits (e.g., brainstem chemoreflexes, limbic structures) involved in stress responses (Del Negro et al., 2018; Guyenet & Bayliss, 2015; Tort et al., 2025). The simultaneous assessment of RespR and RespHRV remains rare in repeated stress protocols, despite their potential to enhance the understanding of stress reactivity.

The primary objective of this study was to characterize physiological responses elicited by the RMST and their evolution across repeated exposures compatible with a SCED protocol. Secondary analyses examined whether these longitudinal trajectories provided evidence of habituation, sensitization, or anticipation according to predefined criteria.

## Methods

### Sample size

The protocol was designed within a multiple-baseline SCED framework across participants, typically involving at least three participants to allow replication across cases (Kratochwill et al., 2010). A sample of 20 participants was selected to accommodate the group-based training intervention delivered within this SCED design. No a priori power analysis was conducted specifically for the group-level analyses reported here. These analyses were exploratory and aimed to characterize physiological responses to the RMST and their evolution across repeated exposures. The findings therefore require confirmation in a larger sample.

### Participants

The sample consisted of 20 participants (10 men, 48ß±ß 9 years; 10 women, 43ß±ß9 years, overall mean age: 45ß±ß9 years), including 3 left-handed and 17 right-handed individuals. Four participants were regular smokers, two were occasional smokers, and fourteen were non-smokers. Two participants presented with an incomplete bundle branch block. At the end of the study, each participant received financial compensation.

### Recruitment

Recruitment was conducted primarily through word of mouth, with preference given to individuals working at the investigation site or residing in its vicinity.

### Inclusion

To participate in the study, the inclusion and exclusion criteria listed in Table 2 were verified by the principal investigator (Pr. AT) and sociodemographic, anthropometric and physiological data were collected. Resting HR, RespR and EDA were recorded over a 5-minute period, and a blood sample was collected to exclude undiagnosed medical conditions such as diabetes, hypertension, cardiac pathologies etc. Out of the 26 individuals who completed the medical inclusion visit, 20 met the eligibility criteria and were enrolled in the study. The remaining six were excluded due to medication use, or scheduling constraints.

**Table 2:** Inclusion and exclusion criteria.

| **Inclusion criteria** | **Exclusion criteria** |
|---|---|
| - Between 18 to 65 years-old<br>- Willing to participate in the study<br>- Provided written informed consent | - Not affiliated with a social security system<br>- Alcohol consumption exceeding public health recommendations (i.e., daily consumption, more than two drinks per day or ten drinks per week)(Santé Publique France et al., 2020))<br>- Use of or addiction to illicit psychoactive substances<br>- Neurodegenerative or cardiovascular disease, cardiac arrhythmia, or hypertension<br>- Severe obesity or anorexia<br>- Chronic treatment with glucocorticoids, benzodiazepines, or anti-inflammatory drugs<br>- Psychiatric, psychological, or neurological disorder<br>- Prior training in Auto-Induced Cognitive Trance<br>- Night shift work<br>- Pregnancy or breastfeeding<br>- Participation in another study<br>- Recent severe emotional distress following a direct personal event (within the past year; e.g., bereavement, accident, assault) |

### Design constraints

Within the context of repeated measurements and brief sessions in a SCED design, we excluded paradigms that were (i) likely to alter variables we wanted to measure or yield limited effects on the autonomic response, (ii) too demanding in terms of duration, logistics, equipment, personnel, cost or (iii) requiring extensive medical or ethical oversight. Physical stressors were excluded for ethical and methodological reasons, especially CO_2_ inhalation, which disrupts gas homeostasis (hypercapnia, pH) and may confound physiological measures. Tasks focusing exclusively on cortisol were also excluded, as cortisol cannot be measured at every session in a SCED design. We therefore prioritized short, inexpensive, repeatable tasks that provide robust ANS markers (HR/HRV, EDA, respiration). In accordance with SCED recommendations, differences between cohorts regarding the number of completed sessions (5, 6, or 7 sessions per participant) were accounted for in the analytical model.

### Repeated Multimodal Stress Test

The task, programmed and displayed on *Presentation* software (Neurobehavioral Systems), was based on the Mannheim Multicomponent Stress Test (Reinhardt et al., 2012) and combined cognitive, emotional, visual, and auditory stressors. It comprised 20 general knowledge questions, 20 mental arithmetic questions, 35 backward image trials, 40 Stroop trials and 10 surprise elements. To increase unpredictability and minimize habituation, the four sub-tasks (general knowledge, arithmetic, Stroop, backward images) and the surprise elements were presented in a unique five-minute block where all the trials were fully randomized and the next trial began as soon as possible (Figure 1). The RMST was not designed to isolate physiological responses to individual stimulus categories. Rather, these different components were combined within a single randomized block to create a brief, complex, and unpredictable challenge, with physiological responses assessed at the level of the task as a whole. The experimenter terminated the block after 5 min; consequently, participants completed a variable number of trials and were not necessarily exposed to the entire trial pool.

**Figure 1:**
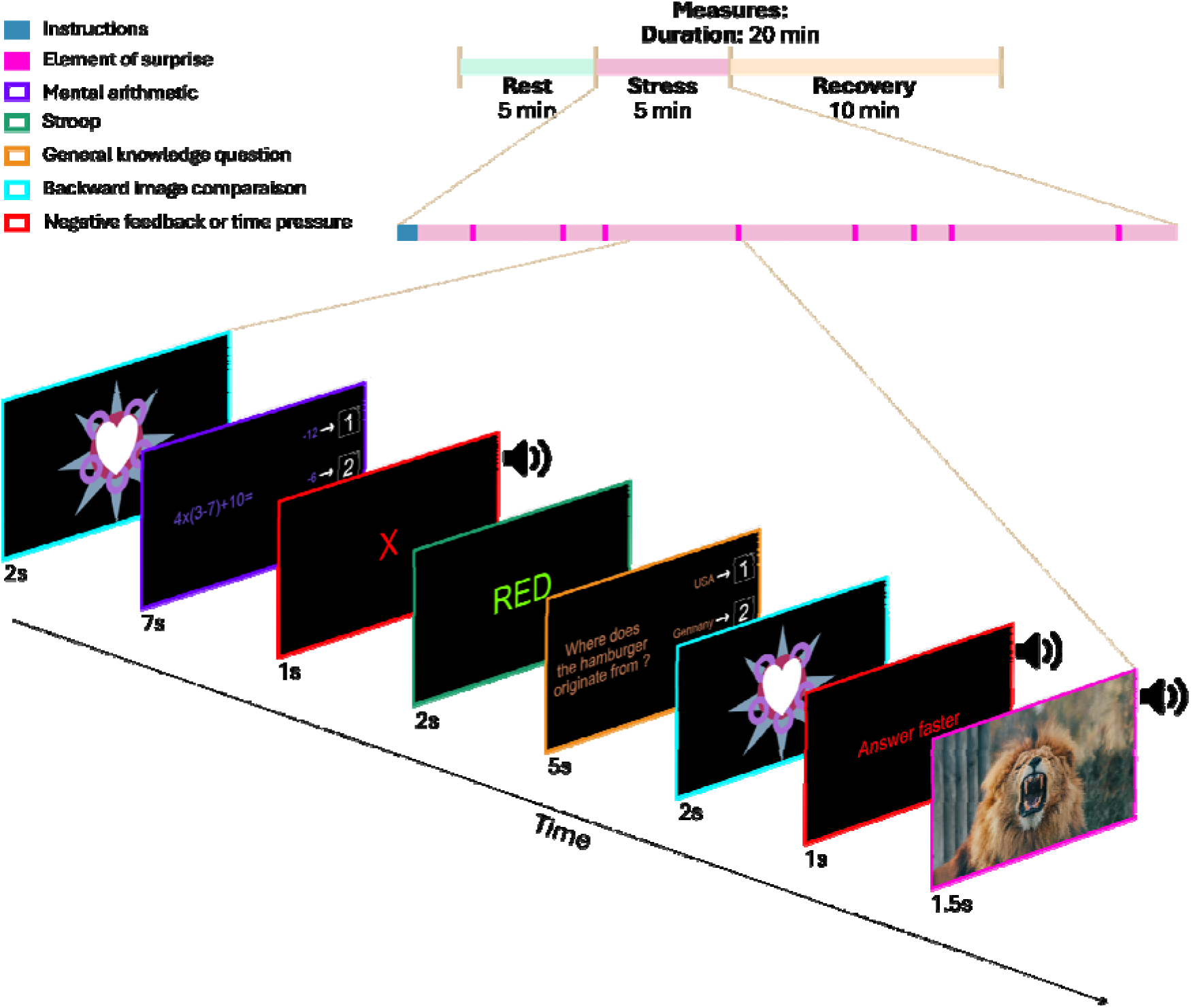
Structure of a RMST session. Each RMST session comprised three consecutive phases: a 5-min rest period, a 5-min stress period, and a 10-min recovery period. The stress phase consisted of a randomized block of four subtasks, with unpredictable elements of surprise, negative feedback and time pressure. The lower panel illustrates an example sequence of events during the stress phase. Colors correspond to the subtask category shown in the legend. Pink, element of surprise; violet, mental arithmetic; green, stroop; orange, general knowledge question; turquoise, backward image comparison; red, negative feedback or time pressure.

Mental arithmetic trials were presented for 7ßs and involved one of the various arithmetic operators. Participants were required to select the correct answer from three response options. General knowledge questions, presented for 5ßs, were drawn from the Wechsler Adult Intelligence Scale (WAIS), books, or online databases (e.g., *culturequizz.com*). Participants selected the correct answer from three alternatives.

In the backward image task, a complex visual stimulus was displayed for 2 s. The trial was then interrupted by one or more trials from other subtasks before a second visual stimulus was presented for 2 s. Participants were instructed to compare the second stimulus with the preceding backward-image stimulus: if the two stimuli differed, they pressed key 1; if they were identical, they pressed key 2.

In the computerized Stroop task, the stimulus was displayed for 2 s and participants pressed keyß 1 for congruent trials and keyß 2 for incongruent trials.

Time pressure was imposed through a limited response window, as in the rMIST (De Calheiros Velozo et al., 2021), and by displaying the message “Respond faster” when response time was exceeded. Incorrect responses were followed by negative visual and auditory feedback: a red cross coupled with a loud buzz sound. In addition, 10 to 15 surprise elements were presented at random intervals throughout the block. Each stimulus consisted of an image–sound pair presented for 1.5 s. Images were selected either from the International Affective Picture System (IAPS), based on normative ratings of negative valence and high arousal, or from the royalty-free image database Vecteezy. Vecteezy images and royalty-free sounds from Freesound were selected by the researchers based on their perceived negative valence and high arousal.

The combination of unpredictability (randomization of sub-tasks and surprise elements), time pressure, negative feedback and multiple cognitive, emotional, visual and auditory modalities was designed to minimize habituation and activate the sympathetic nervous system (SNS). In total, participants completed 5, 6, or 7 task sessions at two-week intervals.

### Procedure

#### Sub-protocol assignment

Once enrolled in the protocol, participants were assigned to a subprotocol comprising 5, 6, or 7 data-collection time points (cohort 1: 7 participants, 7 sessions; cohort 2: 7 participants, 6 sessions; cohort 3: 6 participants, 5 sessions), spaced two weeks apart.

### Follow-up interview

Before each session, participants answered a set of questions designed to assess their general condition, the possible occurrence of difficult life events, and any changes likely to influence the experimental measurements.

### Experimental Setting

Participants were then invited to enter the experimental booth, which was equipped with a desk, a computer screen and keyboard, a chair and an Analog Input Box recording system (2048ß Hz; BioSemi). Electrocardiogram (ECG) was recorded using four electrodes placed on the nape of the neck and below the clavicles (or on the lower left abdomen). A SleepSense 1387-kit respiratory belt and two electrodes for EDA recording were also installed. The EDA electrodes were placed on the medial phalanges of the index and middle fingers of the left hand. Prior to electrode placement, the skin was lightly abraded to enhance electrical signal conductivity with the interstitial fluid (Sequeira et al., 2009). Participants were also equipped with a microphone and on-ear headphones (Figure 2.A).

**Figure 2:**
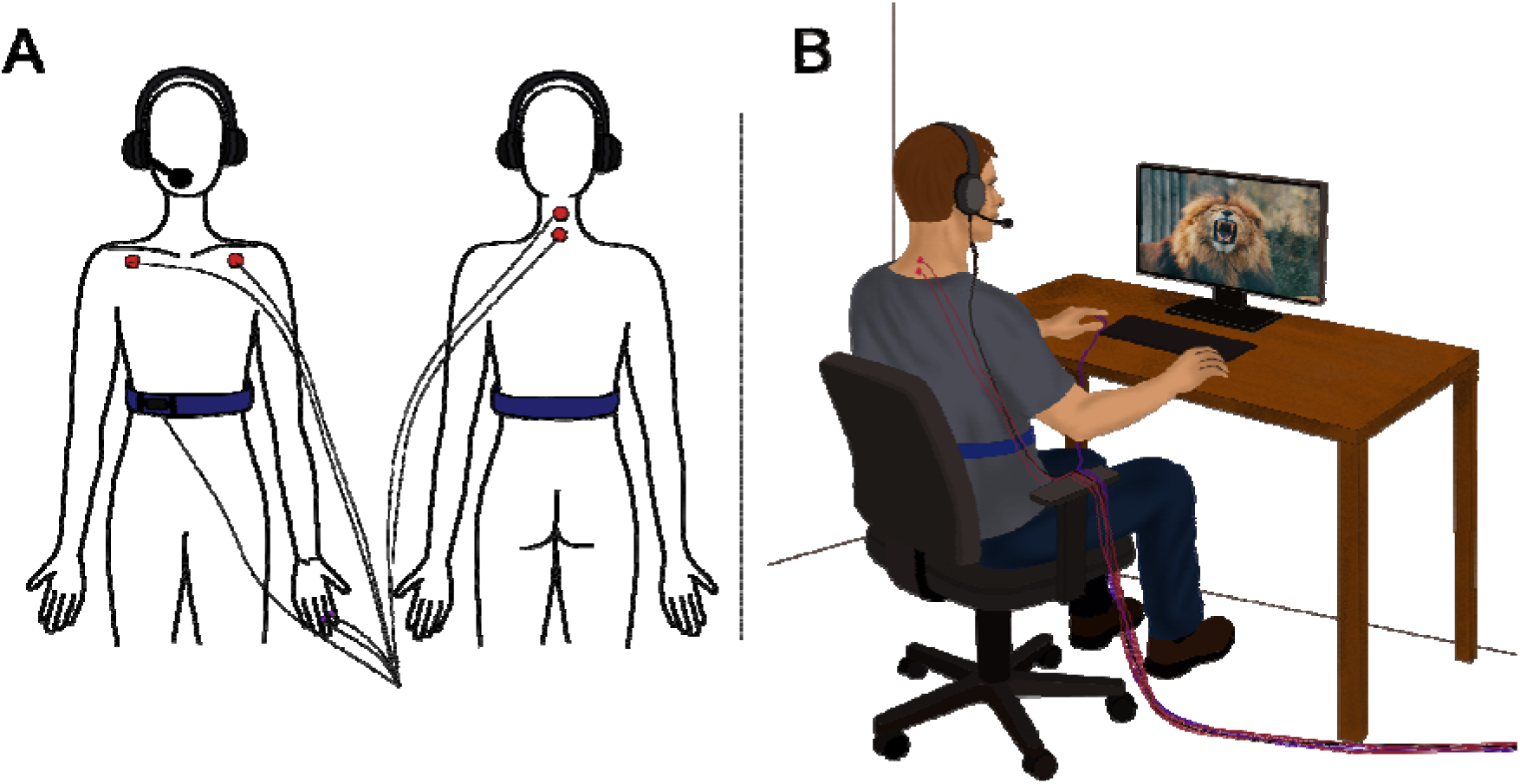
Experimental setup and physiological recordings. **A.** Participants were equipped with on-ear headphones and a microphone. Cardiac activity was recorded using electrocardiography (ECG) with four electrodes placed on the nape of the neck and below the clavicles (or on the lower left abdomen). Respiratory activity was recorded using a thoracic belt and electrodermal activity (EDA) using electrodes placed on the index and middle fingers of the left hand. Signals were acquired using a BioSemi ActiveTwo system at a sampling frequency of 2048 Hz. **B.** Illustration of the Repeated Multimodal Stress Task (RMST) experimental setup.

Then, participants sat on the chair in front of the computer screen and were instructed to place their elbow on the table, with the left arm resting comfortably and relaxed on the tabletop. During the resting phases, the right hand was placed on the table near the numeric keypad of the keyboard. During the stress task, the right hand was positioned on the numeric keypad to enter responses (Figure 2.B).

Physiological measurements were recorded across three successive phases: rest (5 minutes), stress (5 minutes) and recovery (10 minutes). Throughout each phase, participants were instructed to remain still, refrain from speaking and stay awake, while keeping their eyes open. During rest and recovery, they fixated on the word “Rest” displayed on the screen. During stress, they followed the on-screen instructions and responded as quickly and accurately as possible.

### Experimental measures and analysis

#### Physiological measures

Physiological signals (ECG, Respiration, and EDA) were continuously sampled at 2048ß Hz and stored on a hard drive. The collected data were analyzed using a web-based interface developed for the purpose of this study (VM, https://github.com/vicoumich/RespyHRV), which relies in part on the functions from the Python *Physio* (Ghibaudo et al., 2023) and the *NeuroKit2* modules. This interface (Figure 3) allows for interactive and simultaneous visualization of the recorded signals (ECG, respiration, EDA, microphone), as well as manual editing of automatically detected respiratory cycles and R-peaks, including the addition, adjustment, and removal of events (Figure 3).

**Figure 3:**
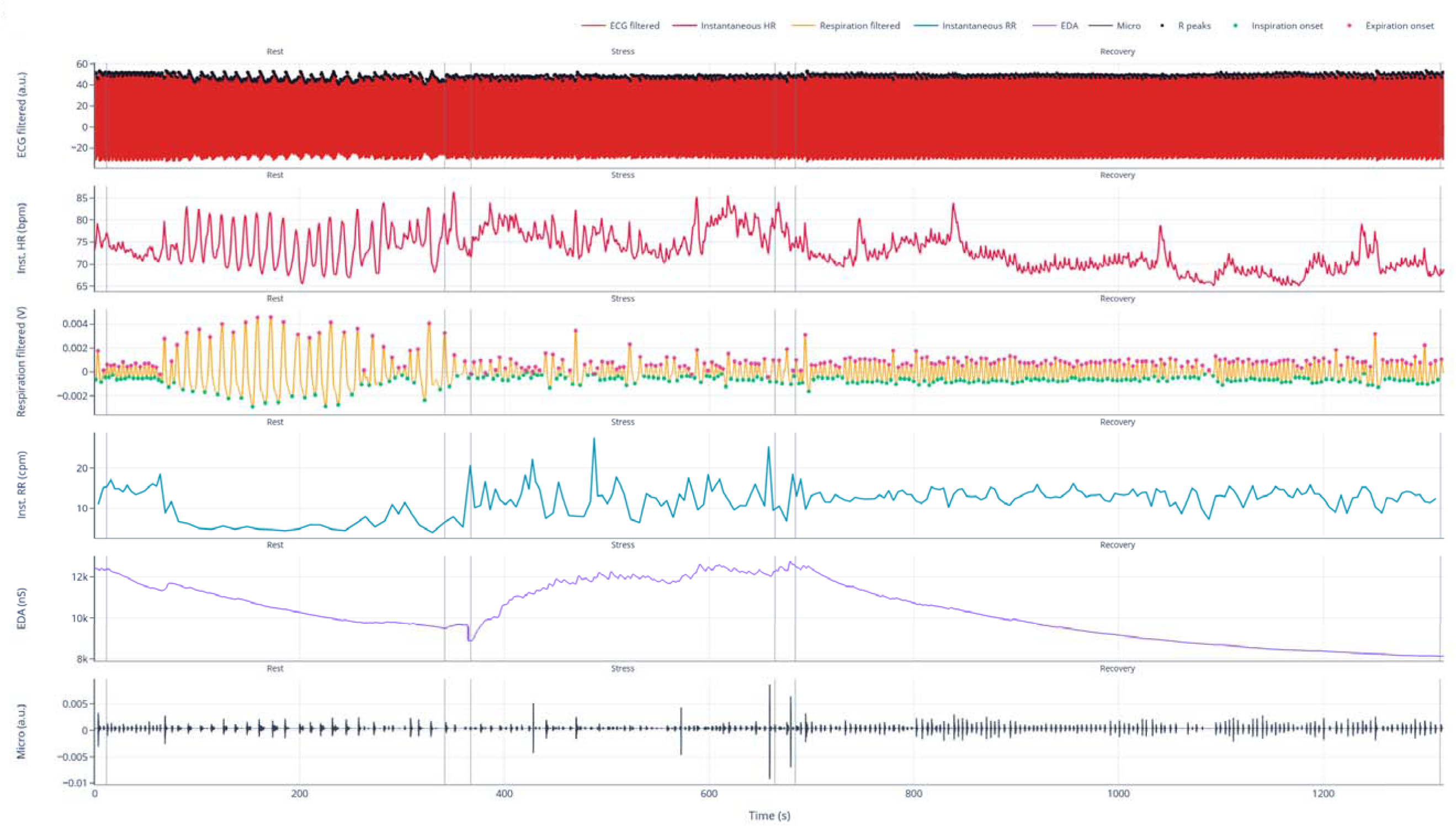
Multimodal physiological signals and preprocessing during the RMST. The figure shows filtered electrocardiogram (ECG; red trace), R-peaks (black dots), instantaneous heart rate (HR; fuchsia), filtered respiration (orange), inspiration and expiration onsets (green and pink dots, respectively), instantaneous respiratory rate (RR; blue), electrodermal activity (EDA; purple), and microphone signal (grey) across Rest, Stress, and Recovery phases. a.u., arbitrary units; bpm, beats per minute; V, volts; nS, nanoSiemens.

#### Respiratory rate

The raw respiratory signal was preprocessed using a second-order Butterworth band-pass filter, with a lower cutoff frequency set at 0.05ß Hz and an upper cutoff manually adjusted for each participant based on the observed respiratory profile, within a range of 0.5–1.2ß Hz. The filtered signal was then smoothed using a Gaussian filter (sigma ranging from 300ßms to 500ßms), in accordance with the practices implemented in the Python *Physio* toolbox.

Respiratory cycles were automatically detected on the preprocessed signal using an extrema-based method relying on adjustable parameters for minimum inter-cycle duration (in seconds) and a robustness threshold based on the Median Absolute Deviation (MAD). For each session and each participant, this semi-automatic respiratory cycle detection was subsequently visually inspected and manually adjusted, including the addition or removal of respiratory cycles and the correction of inspiration and expiration markers (addition, adjustment or removal of erroneous inspiration or expiration).

Atypical respiratory events and behavioral artifacts (2 sessions out of 121) were not excluded but were occasionally corrected manually.

Instantaneous RespR was estimated by linear interpolation of respiratory cycle durations and expressed in cycles per minute (cpm). Mean RespR (cycles per minute) was calculated for each experimental phase (Rest, Stress, and Recovery) based on the identified respiratory cycles.

#### Heart rate

The recorded cardiac signal was processed using a fifth-order IIR Bessel band-pass filter with a frequency range of 5–45ß Hz. The signal was then normalized using the median and the median absolute deviation (MAD). R-peak detection was performed automatically on the preprocessed signal using an adaptive threshold defined from the signal amplitude distribution (threshold set at half of the 99th percentile). A refractory period of 4ßms was applied to prevent double detections of the same local maximum. Abnormal short RR intervals (<ß 400ß ms) were excluded through automatic cleaning. Detected R-peaks were systematically inspected and manually corrected using the analysis interface (addition, adjustment or removal of erroneous peaks).

Instantaneous HR, expressed in beats per minute (bpm), was computed over the entire 20-minute recording. Additional cardiac metrics, including mean HR (mean HR, beats per minute), were calculated separately for each experimental phase (rest, stress, and recovery).

Several standard time-domain HRV metrics were extracted from non-interpolated RR intervals within each experimental phase, including the root mean square of successive differences (RMSSD), the standard deviation of normal-to-normal RR intervals (SDNN) and the percentage of successive RR intervals differing by more than 50ßms (pNN50).

For frequency-domain analyses, RR intervals were linearly interpolated at 4ß Hz and detrended using the smoothness prior method (Tarvainen et al., 2002) to remove slow non-stationary components (Task Force, 1996). Low-frequency (LF_pw_: 0.04–0.15ß Hz) and high-frequency (HF_pw_: 0.15–0.40ß Hz) spectral powers, expressed in ms², were estimated from the power spectral density (PSD) of the RR intervals (ms²/Hz) computed using Welch’s method. RespHRV is defined physiologically by heart-rate fluctuations in phase with breathing, primarily mediated by respiratory modulation of cardiac parasympathetic activity. Therefore, in spectral HRV analysis, the respiratory-related component was identified according to the actual respiratory frequency rather than assumed to fall within the conventional HF band. Indeed, RespHRV can shift into the low-frequency band when respiratory frequency falls below 0.15 Hz (Menuet et al., 2025). Accordingly, respiratory frequency was checked for each phase (rest, stress or recovery). Sessions were excluded from spectral HRV analyses when at least one phase showed at least 5% of respiratory lower than 0.15 Hz. Based on this criterion, 48 out of 120 sessions (40%) were excluded. Given this substantial loss of data, spectral HRV analyses were not retained for the main longitudinal analyses.

#### Respiratory heart rate variability

Respiratory heart rate variability (RespHRV), also known as respiratory sinus arrhythmia (RSA), was estimated as the difference between maximum instantaneous HR during inspiration and the minimum instantaneous HR during expiration for each respiratory cycle (Menuet et al., 2025).

The computation of this measure was based on methods implemented in the *Physio* toolbox and was adapted to the respiratory signal acquired using a piezoelectric sensor. Mean values were calculated over 5-minute windows for each experimental phase (rest, stress, and recovery), and the “rising amplitude” parameter was kept as the primary RespHRV metric (Ghibaudo et al., 2023).

#### Electrodermal response

Extraction of the tonic (skin conductance level, SCL) and phasic (skin conductance responses, SCR) components of electrodermal activity were performed using the EDA_process function from the *NeuroKit2* module (versionß0.2.12). The raw signal was first filtered using a fourth-order Butterworth low-pass filter (cutoff frequency: 3ß Hz) to reduce high-frequency noise. Phasic and tonic components were then obtained using a Butterworth high-pass filter at 0.05ß Hz and a Butterworth low-pass filter at 0.05ß Hz, respectively. Phasic electrodermal responses (SCR) were detected automatically and only events with a rise time between 0.3ßs and 4ßs were retained, in accordance with recommendations aimed at distinguishing physiological phasic responses from noisy fluctuations or tonic activity (Boucsein et al., 2012).

Several metrics were extracted for the tonic component, including the mean skin conductance level (Mean SCL), defined as the absolute mean skin conductance level during each phase, and the SCL slope, defined as the linear regression coefficient of SCL over time across the entire duration of each phase. This slope reflects the temporal variation of tonic skin conductance and is expressed in µS/min. For the phasic component, extracted metrics included the number of electrodermal responses (Number of SCR), their rate per minute (SCR rate), the sum of SCR amplitudes (Sum of SCR amplitudes), the area under the curve of phasic activity (Phasic AUC), and the median SCR rise time (Median rise time) (Boucsein et al., 2012; Dawson et al., 2007).

#### Statistical analysis

To assess physiological reactivity to the RMST and its evolution across repeated exposures, stress reactivity was first evaluated by modelling the difference between the rest and stress phases and its change across sessions. Longitudinal changes were then examined separately for each physiological metric during rest (anticipation) and stress (habituation or sensitization).

Given the longitudinal and hierarchical structure of the data, with repeated measures nested within participants, and the unbalanced design due to three cohorts completing different numbers of sessions (cohort 1: 7 participants, 7 sessions; cohort 2: 7 participants, 6 sessions; cohort 3: 6 participants, 5 sessions), linear mixed-effects models were used as the primary analytical approach. Missing data were present because of technical issues, including one complete missing session for one participant and missing EDA data for one session from another participant. Because cohorts differed in the total number of completed sessions, cohort was included as a fixed effect to adjust for this design imbalance.

The dataset analyzed in the present study forms part of a larger dataset collected within a SCED protocol. The present manuscript focuses exclusively on the rest and stress phases to assess stress reactivity, habituation or sensitization, and anticipation across repeated exposures in order to provide an initial physiological characterization of the RMST across repeated exposures and assess its potential suitability for longitudinal protocols. The recovery phase is not analyzed here, as it will be examined separately in a future manuscript addressing a distinct research question. The future manuscript will therefore not duplicate the analyses or results reported in the present study.

#### Linear mixed-effects models (LMM)

For all longitudinal analyses, session was entered as a continuous variable indexed according to exposure order and coded from 0 onward (0, 1, 2, …), such that the intercept corresponded to the first exposure. To account for differences in the total number of repeated exposures, cohort (participants measured over 5, 6, or 7 sessions) was included as a categorical fixed effect predictor.

#### Model acceptance and prespecified fallback procedure

The random-effects structure was determined according to a prespecified hierarchical procedure based on model convergence, numerical stability, and singularity. For the rest-versus-stress reactivity analysis, an LMM with a participant-specific random intercept was fitted first. If this model failed to meet the acceptance criteria, a Gaussian generalized estimating equation (GEE) model with the same fixed-effects structure was used.

For the analysis of anticipation during the rest phase and habituation or sensitization during the Stress phase, an LMM including both a participant-specific random intercept and a random slope for session was fitted first. If this model failed to meet the acceptance criteria, it was simplified to a random-intercept-only LMM. If the simplified model also failed to meet the criteria, a Gaussian GEE model with the same fixed effects structure was used.

#### Stress reactivity analysis

For stress reactivity analysis, phase (rest vs. stress), session, their interaction and cohort were included as fixed effects. Rest was used as the reference phase and coded as 0, whereas stress was coded as 1. A participant-specific random intercept was included to account for within-participant dependence arising from repeated measurements.

The stress reactivity model was specified as:

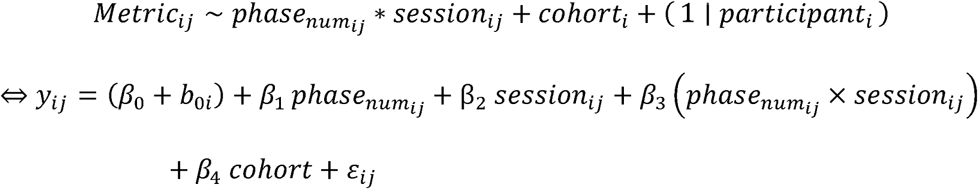

where

– *i* represents a given participant
– *j* represents a given session
– *β*_0_ – *β*_4_ represent fixed effects,
– 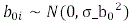 represent random effects,
– 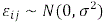 represents the residual error.

With rest coded as the reference phase and sessions indexed from 0, *β*_0_ represented the expected rest value at the first session for the reference cohort. The reference cohort comprises only seven participants, thus it should be interpreted with caution. The phase coefficient *β*_1_ represented the stress-rest difference at the first session, the session coefficient β_2_ represented the linear change across sessions during rest, and the phase x session interaction *β*_3_ tested whether the magnitude of the stress-rest difference changed across repeated exposures.

#### Habituation/sensitization and anticipation analysis

For the remaining longitudinal analyses on habituation/sensitization during the stress phase and anticipation during the rest phase, session and cohort were included as fixed effects. The prespecified first-choice random-effects structure included both a participant-specific random intercept and a participant-specific random slope for session, allowing participants to differ in both their mean response level and their longitudinal trajectory.

The primary model was specified as:

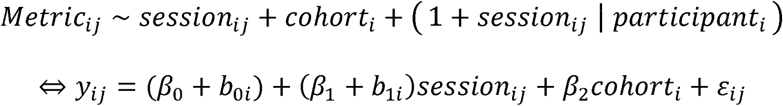

where

– *i* represents a given participant
– *j* represents a given session
– *β*_0_, *β*_1_, *β*_2_ represent fixed effects,
– 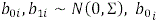 represents the participant-specific random intercept, and 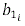 represents the participant-specific random slope when included.
– 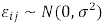 represents the residual error.

When the random-intercept-and-slope model could not be estimated reliably, the same fixed-effects structure was refitted using a participant-specific random intercept only:

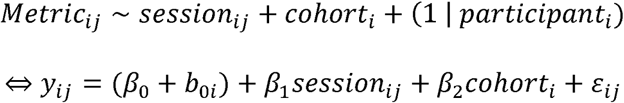

#### Intraclass correlation coefficient

The intraclass correlation coefficient (ICC) reported in the analyses corresponds to the intercept ICC, computed as the proportion of total variance attributable to inter-individual differences in mean response level at the reference point (session = 0):

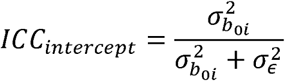

ICC that tends towards 1 indicates between-participant variability, whereas ICC that tends towards 0 reveals more within-participant variability.

#### Estimation and diagnostics

Models retained as LMMs were estimated using restricted maximum likelihood. The significance of fixed effects was assessed using Wald tests. Gaussian GEE models used participant as the clustering variable, an exchangeable working correlation structure, and robust standard errors for Wald tests. GEE coefficients therefore represented population-averaged effects while accounting for within-participant dependence. For retained Gaussian LMMs, model validity was further assessed using graphical residual diagnostics. Inspection of Q-Q plots (Figures S4 and S8) revealed no major deviations from residual normality across the retained models for the stress reactivity, rest, and stress analyses. Q-Q plots derived from an LMM were not interpreted for outcomes ultimately analyzed using GEE.

#### Generalized linear model (GLM)

Because the number of SCR variable follows a discrete distribution, it was analyzed using a generalized linear model (GLM).

Session was entered as a continuous predictor (session index 0, 1, 2, …) to assess changes in the number of retained events across successive exposures to the RMST. Cohort (participants measured over 5, 6, or 7 sessions) was included as an additional categorical predictor.

The general model was specified as follows:

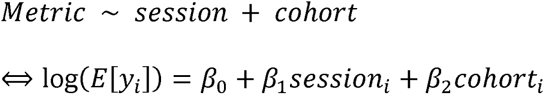

Where

– *y_i_* represents the number of observed phasic events,
– *β*_0_, *β*_1_, *β*_2_ represent fixed effects, and
– E[*y_i_*] is the conditional expectation of the response variable.

Models were estimated using maximum likelihood. The significance of fixed effects was assessed using Wald tests. A significant effect of session was interpreted as a systematic change in the number of detected events over sessions, whereas the absence of a statistically significant session effect was interpreted as no evidence of a systematic linear change across repeated exposures.

#### Interpretation

Stress reactivity was assessed as the fixed effect of phase in the rest vs stress model, with rest coded as the reference phase. A significant positive phase effect (*β_phase_* > 0, *p* < 0.05) indicated higher values during stress than rest at the reference session, whereas a significant negative phase effect (*β_phase_* < 0, *p* < 0.05) indicated lower values during stress than rest.

The phase x session interaction tested whether the magnitude of the stress-rest difference changed linearly across repeated exposures, an increase being shown by *β_phase_*_—*session*_ > 0, *p* < 0.05 and a decrease by *β_phase—session_* < 0, *p* < 0.05. Session-wise post hoc contrasts were then used to identify at which sessions rest and stress differed significantly, with Holm correction applied for multiple comparisons even when the difference at the first session was not significant. Habituation was defined as a significant negative session effect (*β* < 0, *p* < 0.05) on physiological metrics during the stress phase, and sensitization as a significant positive session effect (*β* > 0, *p* < 0.05). Anticipation was assessed as a positive significant session effect (*β* > 0, *p* < 0.05) on Rest metrics. The absence of a statistically significant session effect was interpreted as no evidence of a systematic linear change across repeated exposures.

#### Software

All analyses were conducted in *Python*, primarily using the *SciPy, Statsmodels, Pingouin*, and *Pandas* libraries. Statistical procedures were implemented within a centralized application to automate analyses according to the selected metrics. Statistical significance was set at α = 0.05 for all tests, and model estimates were interpreted together with their confidence intervals.

ChatGPT and Codex (OpenAI) was used to support the development and debugging of statistical analysis scripts, as well as to clarify model specifications and outputs. The authors performed all analyses and independently verified all code, model specifications, numerical results, and statistical interpretations against the original outputs. ChatGPT and Microsoft Copilot were also used for English-language editing and the revision of selected manuscript passages. The authors critically reviewed all AI-assisted revisions and take full responsibility for the content of the article.

## Results

### Stress reactivity

#### Cardiac metrics

At the first session, mean HR was significantly higher during stress than during rest (*β_phase_* = 4.9824, *p_phase_* < 0.001; Figure 4, Table 3) confirming cardiac activation during the task. The phase × session interaction was also significant (*β_phase_*_—session_ = –0.768, *p_phase_*_—session_ = 0. 0467, Table 3), indicating that the stress-rest difference progressively decreased across repeated exposures without reversing. Session-wise comparisons showed that mean HR was significantly higher during stress only at sessions 2 and 3, after Holm correction, consistent with the progressive attenuation captured by the significant interaction term (Table 4).

**Figure 4:**
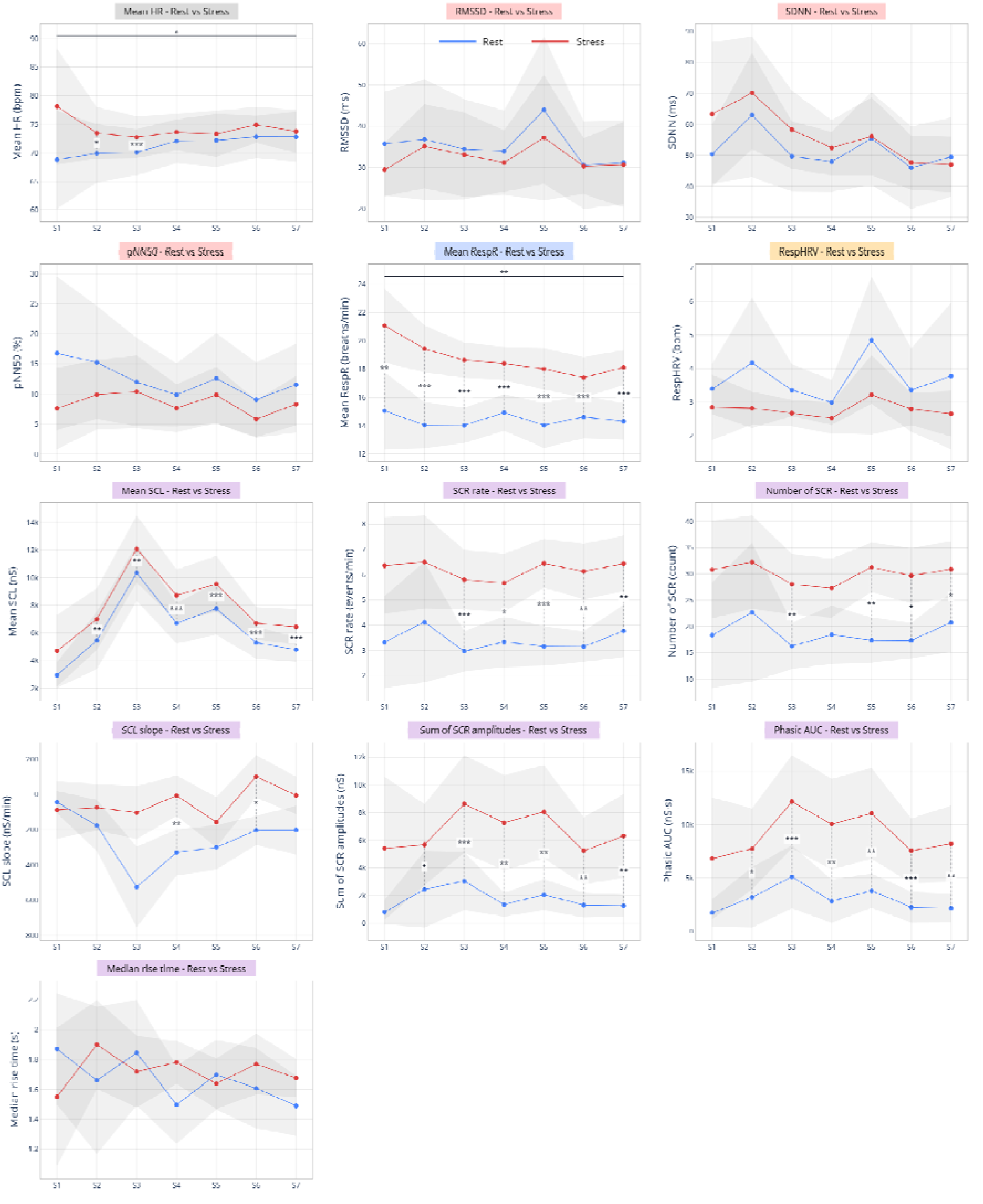
Physiological reactivity across repeated RMST sessions. Mean physiological values during the rest and stress phases are shown across repeated RMST sessions for each metric. Data are presented as means with 95% confidence intervals (shaded areas). Blue lines indicate rest and red lines indicate stress. Session-wise asterisks indicate significant rest–stress differences after correction for multiple comparisons. Horizontal bars indicate significant phase × session interactions, reflecting changes in the magnitude of the rest–stress difference across sessions. Statistical significance thresholds were: *p <0.05, **p < 0.01, and ***p < 0.001. RMST, Repeated Multimodal Stress Task; HR, heart rate; RMSSD, root mean square of successive differences; SDNN, standard deviation of normal-to-normal intervals; pNN50, percentage of successive normal-to-normal intervals differing by more than 50 ms; RespR, respiratory rate; RespHRV, respiratory heart rate variability; SCL, skin conductance level; SCR, skin conductance response; AUC, area under the curve; bpm, beats per minute; ms, milliseconds; nS, nanosiemens; s, seconds.

**Table 3:** Stress reactivity statistical analysis. The table reports estimate from linear mixed-effects models (LMMs) or generalized linear models (GLMs) for the analysis of stress reactivity across physiological metrics. coef_phase estimates the overall difference between stress and rest at the reference session, coef_session estimates the linear change across sessions, and coef_phase_session tests whether the rest–stress difference changed across repeated exposures. Corresponding p-values are reported for each effect. Positive coef_phase values indicate higher values during stress than rest, whereas negative values indicate lower values during Stress. Models were fitted using LMMs for all metrics except for number of SCR (GLM model).

| **Family** | **Metric** | ***β<sub>phase</sub>*** | ***p<sub>phase</sub>*** | ***β<sub>session</sub>*** | ***p<sub>session</sub>*** | ***β<sub>phase−session</sub>*** | ***p<sub>phase−session</sub>*** |
|---|---|---|---|---|---|---|---|
| Cardiac activity | Mean HR | 4.9824 | **p<0.001** | 0.4015 | 0.1462 | -0.768 | **0.0467** |
| Cardiac activity | RMSSD | -3.8821 | 0.4441 | 0.1281 | 0.8909 | 0.4089 | 0.7541 |
| Cardiac activity | SDNN | 11.5379 | **0.019** | -0.2223 | 0.8061 | -2.2756 | 0.0722 |
| Cardiac activity | pNN50 | -4.6861 | **0.0372** | -0.3903 | 0.3458 | 0.4074 | 0.4814 |
| Respiratory activity | Mean RespR | 5.3938 | **p<0.001** | 0.1318 | 0.1762 | -0.3913 | **0.0041** |
| RespHRV | RespHRV | -0.8065 | 0.1492 | 0.0475 | 0.6441 | -0.0343 | 0.8118 |
| EDA | Mean SCL | 1807.2649 | **0.0908** | -379.3792 | 0.0525 | -30.5592 | 0.9111 |
| EDA | SCL slope | 215.1632 | **0.0108** | 16.4409 | 0.2875 | 7.8435 | 0.7169 |
| EDA | SCR rate | 2.6403 | **p<0.001** | -0.0792 | 0.5066 | 0.0423 | 0.7997 |
| EDA | Number of SCR | 0.4611 | **0.0236** | -0.0149 | 0.6797 | 0.0036 | 0.9306 |
| EDA | Sum of SCR amplitudes | 4855.6728 | **p<0.001** | -459.1662 | **0.036** | 48.7539 | 0.8735 |
| EDA | Phasic AUC | 6125.3106 | **p<0.001** | -597.6978 | **0.0261** | 42.0584 | 0.9109 |
| EDA | Median rise time | -0.0406 | 0.7726 | -0.0527 | **0.0405** | 0.0363 | 0.314 |

**Table 4:** Session-wise post hoc comparisons between rest and stress for each physiological metric. For each metric, the table reports the number of sessions showing a significant rest–stress difference after Holm correction for multiple comparisons (n_sig_sessions), the corresponding significant sessions (sig_sessions), and the Holm-adjusted p values for those sessions (sig_p_holm_by_session). The columns min_p and min_p_holm indicate, respectively, the smallest unadjusted and Holm-adjusted p values observed across sessions for each metric. Metrics are grouped by physiological family: electrodermal activity (EDA), heart rate variability and cardiac measures (HRV), respiratory measures (RESP), and respiratory heart rate variability (RespHRV).

| **Family** | **Metric** | **n_sig_sessions** | **sig_sessions** | **sig_p_holm_by_session** | **min_p** | **min_p_holm** |
|---|---|---|---|---|---|---|
| Cardiac activity | Mean HR | 2 | S2, S3 | S2=0.0198, S3=0.0005 | p<0.001 | p<0.001 |
| Cardiac activity | RMSSD | 0 |  |  | 0.2045 | 1 |
| Cardiac activity | SDNN | 0 |  |  | 0.0398 | 0.2789 |
| Cardiac activity | pNN50 | 0 |  |  | 0.051 | 0.3571 |
| Respiratory activity | Mean RespR | 7 | S1, S2, S3, S4, S5, S6, S7 | S1=0.0031, S2=0.0001, S3=0.0001, S4=0.0001, S5=0.0001, S6=0.0001, S7=0.0001 | p<0.001 | p<0.001 |
| RespHRV | RespHRV | 0 |  |  | 0.0353 | 0.2474 |
| EDA | Mean SCL | 6 | S2, S3, S4, S5, S6, S7 | S2=0.0020, S3=0.0059, S4=0.0007, S5=0.0007, S6=0.0003, S7=0.0007 | p<0.001 | p<0.001 |
| EDA | SCL slope | 2 | S4, S6 | S4=0.0025, S6=0.0136 | p<0.001 | 0.0025 |
| EDA | SCR rate | 5 | S3, S4, S5, S6, S7 | S3=0.0005, S4=0.0163, S5=0.0002, S6=0.0016, S7=0.0016 | p<0.001 | p<0.001 |
| EDA | Number of SCR | 4 | S3, S5, S6, S7 | S3=0.0034, S5=0.0019, S6=0.0105, S7=0.0155 | p<0.001 | 0.0019 |
| EDA | Sum of SCR amplitudes | 6 | S2, S3, S4, S5, S6, S7 | S2=0.0456, S3=0.0003, S4=0.0062, S5=0.0062, S6=0.0036, S7=0.0062 | p<0.001 | p<0.001 |
| EDA | Phasic AUC | 6 | S2, S3, S4, S5, S6, S7 | S2=0.0266, S3=0.0007, S4=0.0020, S5=0.0057, S6=0.0008, S7=0.0043 | p<0.001 | p<0.001 |
| EDA | Median rise time | 0 |  |  | 0.0634 | 0.4439 |

At the first session, SDNN was significantly higher during stress than during rest (*β_phase_* = 11.5379 *and p_phase_* = 0.019, Table 3), whereas pNN50 was significantly lower during stress (*β_phase_* = –4.6861 *and p_phase_* = 0.0372, Table 3). By contrast, the phase x session interaction was not significant for either metric, providing no evidence that these stress-rest differences change systematically across repeated sessions (Table 3). Moreover, no individual rest–stress comparison reached significance at any single session after Holm correction for multiple testing (Table 4). Finally, RMSSD showed no significant main effect of phase or phase × session interaction (both *p* > 0.05, Table 3). Overall, these findings indicate that mean HR provides the clearest evidence of cardiac stress reactivity, whereas HRV responses are weaker and less consistent across indices.

#### Respiratory metrics

At the first session, mean RespR was significantly higher during stress than during rest (*β_phase_* = 5.3938, *p_phase_* < 0.001, Figure 4, Table 3), indicating a clear respiratory response to the task. The phase × session interaction was significant (*β_phase_*_—session_ = –0.3913, *p_phase_*_—session_ = 0. 0041, Table 3), showing that the magnitude of the stress-rest difference progressively decreased over repeated exposures.

Unlike mean HR, however, session-wise post hoc comparisons for RespR remained significant throughout the entire protocol (Figure 4). Significant rest–stress differences were observed from session 1 through session 7 (Table 4). Thus, although the amplitude of the respiratory response decreased over time, the distinction between rest and stress remained detectable at every session.

#### RespHRV metric

At the first session, RespHRV amplitude (Figure 4) was lower during stress than during rest, though this effect was not statistically significant (*β_phase_* = –0.8065, *p_phase_* = 0.1492, Figure 4, Table 3). The phase × session interaction was also not significant (*β_phase_*_—session_ = –0.0343, *p_phase_*_—session_ = 0. 8118, Table 3), providing no evidence that the stress–rest difference changed systematically across repeated exposures.

No individual session-wise contrast remained significant after correction for multiple testing (minimum Holm-adjusted *p* = 0.2474, Figure 4, Table 4).

#### Electrodermal metrics

Electrodermal measures provided strong evidence of stress induction (Figure 4, Table 3). At the first session, significant stress-rest differences were observed for SCL slope, SCR rate, number of SCR, sum of SCR amplitudes, and phasic AUC with higher values during stress than during rest (*β_phase_* > 0, *p_phase_* < 0.05, Figure 4, Table 3). These results indicate that the stress phase is associated with increased tonic and phasic electrodermal activity. By contrast, mean SCL was higher during stress than during rest but did not reach statistical significance at the first session (*β_phase_* = 1807.2649, *p_phase_* = 0.0908, Figure 4, Table 3).

However, session-wise post hoc comparisons highlighted significantly higher mean SCL during stress than rest from session 2 to session 7 after Holm correction (Table 4). Median rise time did not differ significantly between rest and stress at the first session (*β_phase_* = –0.0406, *p_phase_* = 0.7726, Figure 4, Table 3) and no session-wise contrast survived Holm correction (*p* = 0.4439, Table 4).

Moreover, the phase × session interaction was not significant for any electrodermal metric (all *p_phase–session_* > 0.05, Table 3), indicating no evidence that the magnitude of the stress-rest difference changed systematically across sessions for these measures.

Session-wise post hoc comparisons were broadly consistent with these results (Table 4). Mean SCL, the sum of SCR amplitudes and phasic AUC differed significantly between rest and stress in six of the seven sessions (S2–S7). SCR rate was significantly higher during stress in five sessions (S3–S7). The number of SCR differed significantly in four sessions (S3, S5, S6, and S7). SCL slope showed significant phase differences only in sessions 4 and 6.

## Habituation and sensitization

### Average group-level changes across sessions

#### Cardiac metrics

Only SDNN showed a significant decrease across sessions, indicating habituation of this metric across repeated exposures (*β* = –2.4327, *p* = 0.0214, Figure S1, Table 5). The remaining cardiac metrics showed no significant changes across sessions (*p* > 0.05, Figure S1, Table 5), providing no statistical evidence that these metrics exhibit systematic habituation or sensitization over repeated exposures.

**Table 5:**
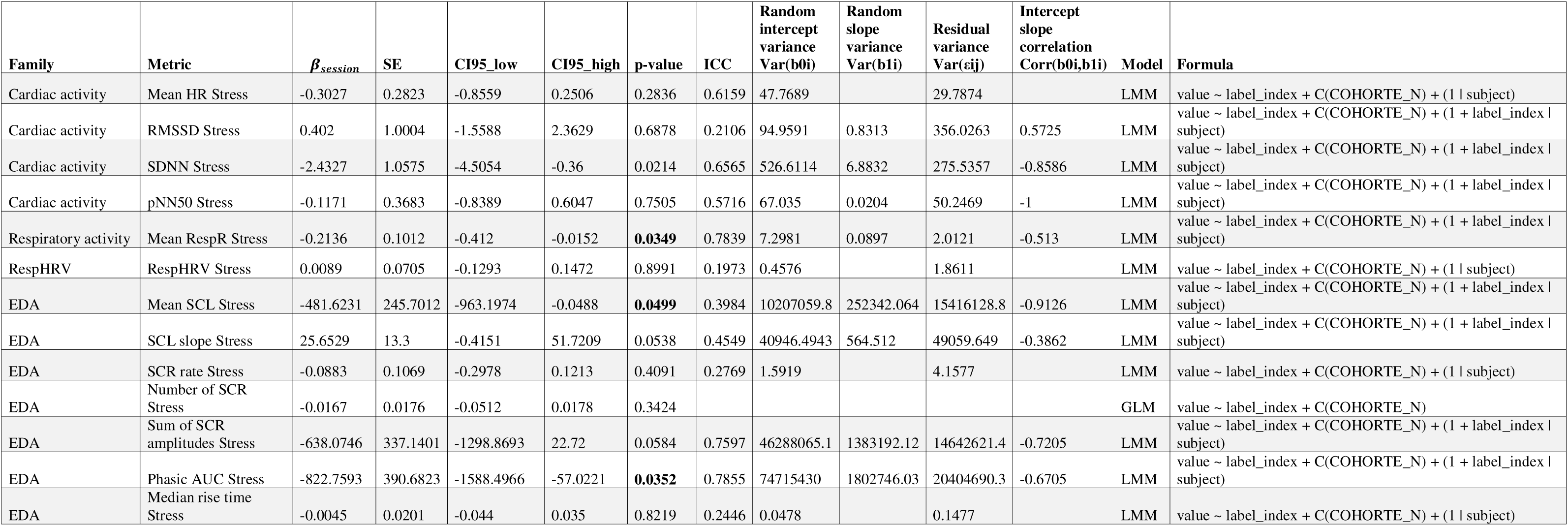
Longitudinal changes across sessions during the stress phase. For each physiological metric, the table presents the estimated effect of session (β), standard error (SE), 95% confidence interval (CI), and p value from the final fitted model. The Model column indicates the final model retained for each metric (LMM or GLM). Intraclass correlation coefficients (ICC) are reported only for metrics whose final model was an LMM. All analyses included 20 participants; the number of observations was 120 for all metrics except EDA metrics, for which 119 observations were available.

#### Respiratory metrics

Mean RespR during stress changed significantly across sessions (*β* = –0.2136, *p* = 0.0349, Figure S1, Table 5), indicating habituation of this metric across repeated exposures.

#### RespHRV metric

RespHRV amplitude during the stress phase did not show a statistically significant change across sessions (*β* = 0.0089, *p* = 0.8991, Figure S1, Table 5), providing no statistical evidence of systematic habituation or sensitization.

#### Electrodermal metrics

During the stress phase, Phasic AUC decreased significantly across sessions (β = −822.7593, *p* = 0.0352, Figure S1, Table 5), indicating habituation of this metric across repeated exposures. Mean SCL showed a decrease across sessions at the statistical threshold (β =

−481.6231, *p* = 0.0499, Figure S1, Table 5), suggesting habituation, although this threshold-level result should be interpreted cautiously.

#### Between– and within-participant variability

Among the metrics for which LMM variance components could be estimated during the stress phase, ICC values indicated heterogeneous between– and within-participant variability across physiological domains (Figure S2, Table 5). The largest between-participant contributions was observed for phasic AUC (ICC = 0.79), mean RespR (ICC = 0.78), the sum of SCR amplitudes (ICC = 0.76), SDNN (ICC = 0.66), mean HR (ICC = 0.62), indicating that a substantial proportion of their variance reflects stable differences in physiological response levels across participants during stress. More moderate ICC values were observed for pNN50 (ICC = 0.57), SCL slope (ICC = 0.45), and Mean SCL (ICC = 0.40), showed a more mixed contribution of between– and within-participant variability. By contrast, lower ICC values were observed for SCR rate (ICC = 0.28), median rise time (ICC = 0.24), RMSSD (ICC = 0.21), and RespHRV amplitude (ICC = 0.20), suggesting a larger contribution of within-participant variability or residual variability for these metrics. ICC was not estimated for the number of SCR because this count metric was analyzed using a Poisson GLM rather than an LMM.

Descriptive intercept–slope plots provided complementary information on individual trajectories during the stress phase (Figure S3). These plots show that participants differed not only in their initial physiological levels, but also in the direction and magnitude of change across sessions. For several metrics, points were distributed on both sides of the zero-slope reference line, indicating that some participants show decreasing trajectories whereas others show stable or increasing trajectories during repeated stress exposures. Together, these plots highlight substantial heterogeneity in individual response profiles, suggesting that group-level estimates may mask distinct longitudinal patterns across participants.

### Anticipation

#### Average group-level changes across sessions

During rest, most physiological metrics remained stable across sessions (*p*>0.05, Figure S5, Table 6) providing no evidence of increasing anticipatory physiological activation over repeated RMST exposures. Two electrodermal metrics showed significant decreases across sessions: phasic AUC (*β* = –440.7636, *p* = 0.0292, Table 6) and median rise time (*β* = –0.0642, *p* = 0.0349, Table 6). Because these effects were negative, they did not support anticipatory sensitization. Instead, they suggested a reduction in some rest-phase electrodermal features across repeated exposures.

**Table 6:** Longitudinal changes across sessions during the Rest phase. For each physiological metric, the table presents the estimated effect of session (β), standard error (SE), 95% confidence interval (CI), and p value from the final fitted model. The Model column indicates the final model retained for each metric (LMM, or GLM). Intraclass correlation coefficients (ICC) are reported only for metrics whose final model was an LMM. All analyses included 20 participants; the number of observations was 120 for all metrics except EDA metrics, for which 119 observations were available

| **Family** | **Metric** | ***β<sub>session</sub>*** | **SE** | **CI95_low** | **CI95_high** | **p-value** | **ICC** | **Random intercept variance Var(b0i)** | **Random slope variance Var(b1i)** | **Residual variance Var(εij)** | **Intercept slope correlation Corr(b0i.b1i)** | **Model** | **Formula** |
|---|---|---|---|---|---|---|---|---|---|---|---|---|---|
| Cardiac activity | Mean HR Rest | 0.3464 | 0.2847 | -0.2117 | 0.9045 | 0.2238 | 0.6575 | 55.8981 | 0.0405 | 29.1166 | 0.2051 | LMM | value ~ label_index + C(COHORTE_N) + (1 + label_index \| subject) |
| Cardiac activity | RMSSD Rest | 0.2302 | 0.8922 | -1.5185 | 1.9789 | 0.7964 | 0.6035 | 452.9211 |  | 297.6021 |  | LMM | value ~ label_index + C(COHORTE_N) + (1 \| subject) |
| Cardiac activity | SDNN Rest | -0.3305 | 0.7974 | -1.8934 | 1.2324 | 0.6785 | 0.7157 | 598.5805 |  | 237.7194 |  | LMM | value ~ label_index + C(COHORTE_N) + (1 \| subject) |
| Cardiac activity | pNN50 Rest | -0.2586 | 0.4262 | -1.0941 | 0.5768 | 0.544 | 0.7126 | 168.4247 |  | 67.9238 |  | LMM | value ~ label_index + C(COHORTE_N) + (1 \| subject) |
| Respiratory activity | Mean RespR Rest | 0.0919 | 0.083 | -0.0709 | 0.2547 | 0.2684 | 0.7439 | 7.4911 |  | 2.5784 |  | LMM | value ~ label_index + C(COHORTE_N) + (1 \| subject) |
| RespHRV | RespHRV Rest | 0.0395 | 0.1417 | -0.2382 | 0.3172 | 0.7804 | 0.2858 | 1.5134 | 0.1836 | 3.7819 | 0.9815 | LMM | value ~ label_index + C(COHORTE_N) + (1 + label_index \| subject) |
| EDA | Mean SCL Rest | -397.1241 | 225.8361 | -839.7628 | 45.5147 | 0.0787 | 0.2799 | 5148204.0847 | 175399.7091 | 13243706.9466 | -0.8668 | LMM | value ~ label_index + C(COHORTE_N) + (1 + label_index \| subject) |
| EDA | SCL slope Rest | 16.8431 | 15.9699 | -14.4578 | 48.1441 | 0.2916 | 0.1648 | 18900.217 | 19.1574 | 95817.9258 | -0.6177 | LMM | value ~ label_index + C(COHORTE_N) + (1 + label_index \| subject) |
| EDA | SCR rate Rest | -0.0449 | 0.1321 | -0.3037 | 0.2139 | 0.7339 | 0.4877 | 3.914 | 0.1102 | 4.1109 | -0.9939 | LMM | value ~ label_index + C(COHORTE_N) + (1 + label_index \| subject) |
| EDA | Number of SCR Rest | -0.0063 | 0.0352 | -0.0753 | 0.0627 | 0.8575 |  |  |  |  |  | GLM | value ~ label_index + C(COHORTE_N) |
| EDA | Sum of SCR amplitudes Rest | -425.8034 | 240.5863 | -897.3526 | 45.7459 | 0.0768 | 0.8015 | 22011364.4638 | 815084.4891 | 5451639.6539 | -0.9853 | LMM | value ~ label_index + C(COHORTE_N) + (1 + label_index \| subject) |
| EDA | Phasic AUC Rest | -440.7636 | 202.1622 | -837.0015 | -44.5257 | **0.0292** | 0.1961 | 3628531.9434 |  | 14871238.3275 |  | LMM | value ~ label_index + C(COHORTE_N) + (1 \| subject) |
| EDA | Median rise time Rest | -0.0642 | 0.0304 | -0.1239 | -0.0045 | **0.0349** | 0.1611 | 0.0647 |  | 0.3372 |  | LMM | value ~ label_index + C(COHORTE_N) + (1 \| subject) |

#### Between– and within-participant variability

Among metrics fitted with LMMs during the Rest phase, ICC values indicated heterogeneous between– and within-participant variability across physiological domains (Table 6). The largest between-participant contributions were observed for the sum of SCR amplitudes (ICC = 0.80), mean RespR (ICC = 0.74), SDNN (ICC = 0.72), pNN50 (ICC = 0.71), mean HR (ICC = 0.66), and RMSSD (ICC = 0.60), indicating that a substantial proportion of variance in these measures reflects stable between-participant differences in overall physiological level during Rest. More moderate ICC values were observed for SCR rate (ICC = 0.49), RespHRV amplitude (ICC = 0.29), mean SCL (ICC = 0.28), phasic AUC (ICC = 0.20), SCL slope (ICC = 0.16), and median rise time (ICC = 0.16), suggesting a larger contribution of within-participant or residual variability for these metrics. Empirical intercept–slope plots provided complementary descriptive information on individual trajectories during the Rest phase (Figure S7). These plots show that participants differed not only in their overall physiological level, but also in the direction and magnitude of change across sessions. For several metrics, points were distributed on both sides of the zero-slope reference line, indicating that some participants showed decreasing trajectories whereas others showed stable or increasing trajectories across sessions. Together, these plots indicated substantial heterogeneity in individual profiles during rest, suggesting that group-level estimates may mask distinct longitudinal patterns across participants. Because these figures were constructed as descriptive subject-level intercept–slope summaries, they should be interpreted as visual complements to the models rather than as direct estimates of model-based random effects.

## Discussion

The RMST was designed to assess whether a short, repeatable, multimodal stress task could elicit reproducible autonomic responses across multiple sessions, while quantifying habituation, sensitization, or anticipation. Our results show that RMST elicits measure-specific physiological stress responses across sessions, with clear stress-rest differences in cardiac, respiratory and electrodermal metrics. At the group level, partial habituation was observed for specific components during the stress phase, including RespR, SDNN, Phasic AUC and SCL, though the latter was at the statistical threshold. Importantly, no evidence of sensitization or anticipation was detected, and the respiratory stress-rest difference remained significant at every session, indicating that a detectable physiological response to the task persisted throughout the protocol. Electrodermal metrics showed stable stress-rest differences across sessions, suggesting that their magnitude did not systematically change with repetition.

### Originality of the RMST task: integration of respiratory metrics

A key strength of the RMST is its simultaneous assessment of RespR and RespHRV, which are seldom assessed together in repeated stress protocols. Although RespHRV (or RSA) has been measured in some stress paradigms (e.g., MAST, SSST, TSSST; Maeda, 2022; Seddon et al., 2020; Van der Mee et al., 2020), RespR is often overlooked. In this study, mean RespR habituated across sessions, which may reflect adaptation of brainstem chemoreflexes or limbic circuits (Guyenet & Bayliss, 2015). By contrast, RespHRV remained stable, with no evidence of stress reactivity, habituation, or anticipation, consistent with relatively stable cardiorespiratory coupling. During stress, mean RespR was significantly higher than during Rest, whereas RespHRV showed descriptively lower mean values. Hirsch and Bishop (1981) demonstrated that RespHRV amplitude decreases as breathing frequency increases when tidal volume is held constant (Hirsch & Bishop, 1981). Thus, the lower RespHRV amplitude observed during stress may partly reflect the concomitant increase in mean RespR. However, as tidal volume was not quantified in the present study, the respective contributions of respiratory frequency, tidal volume, and cardiac autonomic modulation could not be disentangled (Ritz, 2024). This dissociation between RespR and RespHRV highlights the value of integrating respiratory metrics to capture dimensions of stress beyond classical ANS activity.

### Methodological insight: RespHRV vs. HF-HRV

In many psychophysiological studies, RespHRV (or RSA) has been equated with HF-HRV (Grossman & Taylor, 2007; Porges, 1995; Quigley et al., 2024), assuming it falls within the 0.15–0.40 Hz frequency band (Task Force, 1996). However, this assumption is only valid when the participant’s respiratory frequency falls within the HF band (Menuet et al., 2025). RespHRV/HF-HRV amplitude is strongly influenced by respiratory rate and tidal volume and cannot be interpreted independently of breathing pattern (Grossman & Taylor, 2007; Hirsch & Bishop, 1981; Quigley et al., 2024; Ritz, 2024). In the present study, 40% of sessions were excluded from spectral HRV analyses because at least one phase contained more than 5% of respiratory cycles below 0.15 Hz, indicating that the respiratory-related component of HRV often falls outside the conventional HF band and shifts toward the LF range. Therefore, assimilating RespHRV with HF-HRV without parallel respiratory assessment may lead to misclassification of the physiological signal, and invalid interpretation of the data. Our results are consistent with recent expert recommendations proposing the term RespHRV to emphasize that respiratory-linked heart-rate fluctuations may occur in both LF and HF bands and should not be reduced to HF-HRV alone (Menuet et al., 2025).

### Stress metrics and physiological adaptation

Our findings suggest measure-specific patterns of adaptation in repeated RMST exposure. During Rest, most metrics showed no significant change across repeated exposures, except for Phasic AUC and median rise time, which decreased significantly. During stress, mean RespR, SDNN, Phasic AUC, and mean SCL decreased across repeated exposures, though the mean SCL effect was at the statistical threshold. Mean RespR provided the strongest evidence of habituation, as it decreased during stress, showed no significant change during rest and showed a significant attenuation of the stress-rest difference across sessions. SDNN also decreased during stress while showing no significant change during rest, suggesting habituation with no significant sign of anticipation. However, the phase × session interaction was not significant for SDNN, nor was the session-specific stress–rest contrast after Holm correction.

For electrodermal metrics, Phasic AUC decreased across repeated sessions during both stress and rest, and values were significantly higher during stress than rest in every session. However, the absence of a significant phase × session interaction provides no clear evidence of stress-specific habituation. This pattern is compatible with habituation to the experimental context. Mean SCL showed a threshold-level decrease during stress, together with a non-significant decreasing trend during rest, suggesting partial attenuation of tonic electrodermal arousal but no clear stress-specific effect.

In contrast, RespHRV and mean HR were more stable, with no significant change detected in RespHRV across all sessions. Overall, the physiological pattern was therefore heterogeneous across systems and measures: cardiac indices showed mixed responses, electrodermal habituation was limited to selected tonic and phasic components, and respiratory reactivity persisted despite partial attenuation. These findings suggest a moderate and measure-specific reduction in stress reactivity, consistent with both habituation to repeated stress exposure and acclimatization to the experimental setting (Bachmann et al., 2019; Barthel et al., 2025; Boesch et al., 2014; De Calheiros Velozo et al., 2021; Laborde et al., 2017; Minkley et al., 2014; Quaedflieg et al., 2017). Thus, RespHRV and mean HR may be promising outcomes for longitudinal assessments of stress requiring sustained stress reactivity, while RespR and EDA may capture adaptation across repeated exposures.

This heterogeneity may partly reflect differences in the activation and regulation of the underlying physiological processes. EDA depends predominantly on cholinergic activation of eccrine sweat glands through muscarinic receptors, with a smaller potential contribution from adrenergic stimulation (Baker, 2019). Its central regulation involves regions implicated in attention, emotional processing, and learning, including prefrontal, cingulate, and amygdala circuits (Critchley, 2002). Respiratory rhythm emerges from brainstem pattern-generating networks, modulated by suprapontine inputs and chemical and mechanical feedback, allowing breathing to adjust to metabolic, emotional, and behavioral demands (Guyenet & Bayliss, 2015). Cardiac regulation involves interacting cholinergic and noradrenergic neural inputs, circulating catecholamines, and reflex mechanisms; these neural influences can operate reciprocally or through coactivation rather than as a simple balance between opposing drives (Paton et al., 2005). RespHRV additionally reflects interacting respiratory, neural, reflex, and mechanical influences and should not be equated with a direct measure of central vagal outflow (Grossman, 2024). These functionally differentiated but interacting regulatory processes may therefore exhibit different trajectories across repeated exposures, consistent with an integrated view of nervous system organization (Barboi & Macefield, 2025). Such differences do not imply that one measure is intrinsically more informative than another; rather, these measures provide complementary information about the physiological response and its adaptation. Moreover, group-level effects may obscure individual response profiles, including differences in the magnitude and direction of changes across sessions (Kratochwill et al., 2010). Examining these profiles in longitudinal protocols could help distinguish shared patterns of adaptation from individual trajectories and identify the measures most informative for each participant.

### Comparison with existing stress paradigms

Among the repeated paradigms considered here, the rMIST and the TSST provide particularly relevant comparators for the RMST. The rMIST, repeated twice at a one-week interval, elicits stable autonomic responses (De Calheiros Velozo et al., 2021). In contrast, the TSST, typically repeated twice with intervals ranging from 1 to 7 days, shows more heterogeneous responses across repetitions (Barthel et al., 2025). In the present study, the RMST was repeated 5 to 7 times (depending on the cohort), with a two-week interval between sessions, resulting in both a higher number of exposures and a more spaced repetition schedule than in previous paradigms. In this context, the habituation observed appears moderate and specific to certain metrics rather than global, suggesting progressive physiological adaptation rather than a complete attenuation of the stress response.

Importantly, the analyses provide no evidence of statistically significant sensitization or anticipatory effects across repeated RMST exposures, a pattern of particular relevance when considering repeated stress paradigms (Dedovic et al., 2005; Dickerson & Kemeny, 2004; Moran et al., 2022). While habituation may reflect adaptive regulation, the absence of habituation has been discussed as a potential contributor to allostatic load (Barthel et al., 2025). In the present study, the lack of statistically significant evidence for sensitization or increasing anticipation, coupled with a partial and specific habituation, does not support a progressive worsening of physiological stress markers across repeated exposures, and provides initial support for further evaluation of the RMST in longitudinal stress protocols.

### Inter-individual heterogeneity and implications for SCED designs

The current study also highlights substantial inter-individual heterogeneity. Variance component analyses revealed that cardiac, respiratory, and RespHRV metrics showed different ICC values depending on the metric and condition, suggesting both between– and within-participant differences in overall physiological levels. Empirical intercept-slope plots reveal variability in both baseline levels and individual trajectories across sessions. Some participants show decreasing responses over time, whereas others display stable or increasing profiles, even when group-level effects are weak or absent. These findings further support the relevance of SCED framework to evaluate the effects of interventions on stress responses, as such designs are particularly well suited to characterizing individual variability when data exhibit both high inter– and intra-individual variability (Kratochwill et al., 2010).

### Limits of the study

#### Respiratory measurement constraints

Respiratory findings should be interpreted with measurement constraints in mind. Although respiratory rate was recorded, tidal volume was not measured. Given that respiratory rate and tidal volume can both influence RespHRV/HF-HRV estimates, current standards recommend reporting both when interpreting respiratory influences on HRV measures (Ritz, 2024). Thus, RespHRV findings here reflect cardiorespiratory coupling under spontaneous breathing, without allowing us to disentangle the contributions of breathing frequency and tidal volume. Additionally, respiration was measured using a respiratory belt, which, while suitable for estimating respiratory cycles, did not provide a calibrated measure of tidal volume. Because the respiratory belt was removed and repositioned at each session, small variations in placement and tension across repeated exposures were likely unavoidable. Variations in belt placement and tension across sessions may have introduced additional measurement errors, potentially affecting respiratory signal analysis.

#### Protocol and Experimental Constraints

The protocol was designed within a multiple-baseline SCED framework, with three cohorts completing 5, 6, or 7 sessions. This constraint, combined with missing data and variability in session timing, may have influenced the results (Dickerson & Kemeny, 2004; Laborde et al., 2017). In addition, the relatively small sample size (N = 20) limits statistical power, particularly for detecting small effects and for characterizing inter-individual differences. Although the repeated-measures design provided multiple observations per participant and allowed within-participant changes to be examined across sessions, these repeated observations do not compensate for the limited number of participants. Future studies should therefore replicate these findings in a larger sample and, ideally, use the same number of repeated sessions for all participants.

Another limitation is the absence of a session-specific subjective assessment of stress elicited by the RMST. Although a pre-session interview was conducted to assess participants’ general condition, potentially difficult life events, and changes likely to influence physiological measurements, subjective stress induced by the task itself was not assessed. Therefore, the present study characterizes physiological responses to the RMST but cannot determine how these responses relate to participants’ subjective stress experience. Future studies should include a brief subjective stress assessment at each session alongside physiological measurements.

Psychosocial paradigms like the TSST are more likely to modulate the HPA axis than the ANS, often revealing distinct cortisol responder profiles (Dickerson & Kemeny, 2004; Kirschbaum et al., 1993; Schemer et al., 2018; Smeets et al., 2012). The RMST, repeated up to seven times at two-week intervals, was designed to be brief (5ßmin), so HPA axis activity was not assessed. However, given that repeated stress tasks like the rMIST or TSST induce HPA-axis habituation and anticipatory effects (Barthel et al., 2025; De Calheiros Velozo et al., 2021), future studies should examine whether the RMST similarly affects HPA-axis activity.

#### Task optimization opportunities

While the RMST incorporate loss of control and unpredictability (randomization, multiple stressor modalities, surprise elements, and time pressure), these components may have become more predictable across sessions (Dickerson & Kemeny, 2004). Some images used for surprise elements were not drawn from the IAPS database and lacked formal validation, potentially reducing their emotional impact. Comparing two versions of the RMST with varying numbers of surprise elements could clarify their role in limiting habituation.

Dickerson etßal. emphasize the importance of social evaluation in the stress response (Dickerson & Kemeny, 2004), a component not included in the RMST. Incorporating a participant ranking system or replacing buzzer sounds with recorded human feedback could enhance social evaluative threat. Introducing financial incentive, as in the MMST paradigm, might also help limit habituation (Reinhardt et al., 2012).

Finally, the cognitive component could be refined. Mental arithmetic tasks proved challenging for many participants, potentially reducing engagement. Simplifying the arithmetic problems and shortening the response window could help maintain time pressure while preserving attention.

These potential improvements do not invalidate the current findings but suggest avenues for further optimizing the RMST, particularly for limiting habituation in SCED protocols where repeated exposures are required.

## Conclusion

In conclusion, the RMST addresses key challenges in repeated stress exposure research by providing a brief and repeatable challenge for longitudinal designs. It elicited measure-specific physiological stress responses across sessions, with no evidence of anticipation or sensitization and only limited habituation in specific components. The stability of most physiological markers, coupled with the absence of statistical evidence for anticipatory autonomic activation, provides initial support for its potential use in repeated-measures and single-case experimental designs. Further studies should replicate these findings in larger samples with a consistent number of sessions across participants, incorporate session-specific subjective stress assessments, examine HPA-axis responses, and further evaluate its methodological robustness for longitudinal stress research.

### Ethics declaration

In accordance with Article L.1121-4 of the French Public Health Code, this research received a favorable opinion from the Committee for the Protection of Persons (CPP) of Île-de-France VIII on 23 July 2024, and the French National Agency for the Safety of Medicines and Health Products (ANSM) was informed of this favorable opinion. All participants provided written informed consent before taking part in the study.

The processing of personal data within the framework of this research complies with the Reference Methodology MR-001 established by the French Data Protection Authority (Commission Nationale de l’Informatique et des Libertés, CNIL) (12 December 2023, reference 2232151).

To cover its liability and that of all individuals involved in the conduct of the research, in accordance with Article L.1121-10 of the French Public Health Code, the association TranceLab Training Institute, sponsor of this research, subscribed to a civil liability insurance policy with CNA Insurance Company (Europe) S.A., 52–54 rue de la Victoire, 75009 Paris (Policy No. 10539846).

## Supporting information

Raw Data

## Acknowledgments

We thank Corine Sombrun, François-Xavier Alario and Gaëlle Guiraudie-Capraz for their expertise and support. The study was supported by Aix-Marseille University, CNRS, Inserm and funded by TranceScience Research Institute.

## Authors contributions

Design of the study: Sabrina Rodrigues, Clément Menuet, Christian Gestreau, Sophie Chen, Aurélie Bidet-Caulet, Amandine Fernandez, François Féron, and Agnès Trébuchon. Data collection: Sabrina Rodrigues and Sophie Chen. Data analysis: Sabrina Rodrigues, Clément Menuet, Victor Michel, Christian Gestreau, and Agnès Trébuchon. Manuscript writing – Original draft preparation: Sabrina Rodrigues, François Féron, and Agnès Trébuchon. Manuscript writing – Review et Editing: Sabrina Rodrigues, Clément Menuet, Victor Michel, Christian Gestreau, Sophie Chen, Aurélie Bidet-Caulet, Amandine Fernandez, François Féron, and Agnès Trébuchon.

