## Supplemental Figures for "Characterizing physiological responses to the Repeated Multimodal Stress Task across repeated exposures"

### Supplementary figures

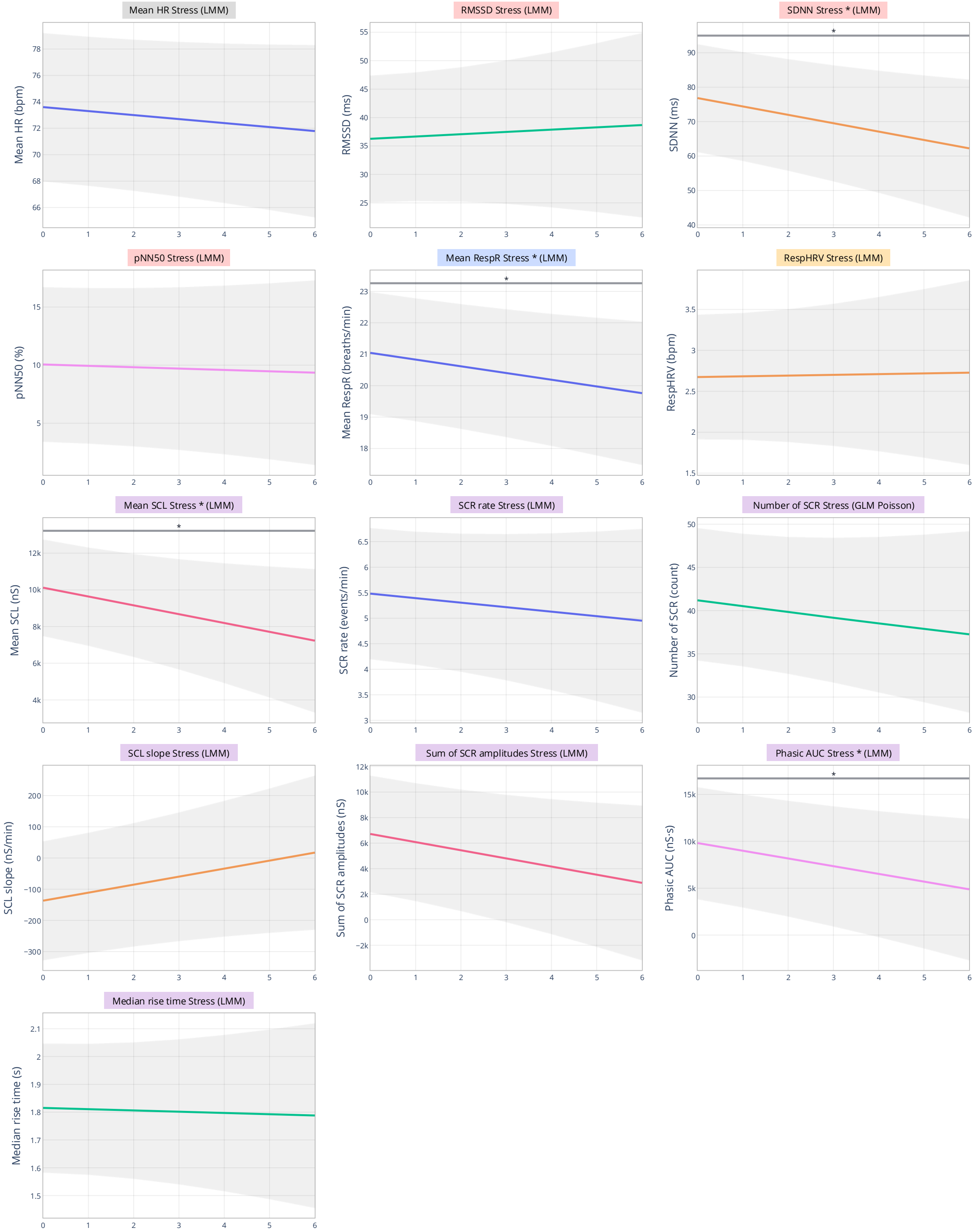



*Figure supp. 1*: **Changes during the stress phase across sessions.** Each panel shows the estimated change across sessions for one physiological metric during the stress phase. Lines represent model-estimated values and shaded areas represent 95% confidence intervals. Panel titles indicate the final statistical model retained for each metric. Statistical significance thresholds were: *$p < 0.05$, **$p < 0.01$, and ***$p < 0.001$. Significant decreases across sessions were observed for SDNN, mean respiratory rate, mean skin conductance level and phasic area under the curve, consistent with partial habituation during repeated stress exposures. LMM, linear mixed model; GLM, generalized linear model; HR, heart rate; RMSSD, root mean square of successive differences; SDNN, standard deviation of normal-to-normal intervals; pNN50, percentage of successive normal-to-normal intervals differing by more than 50 ms; RespR, respiratory rate; RespHRV, respiratory heart rate variability; SCL, skin conductance level; SCR, skin conductance response; AUC, area under the curve; bpm, beats per minute; ms, milliseconds; nS, nanoSiemens; s, seconds.

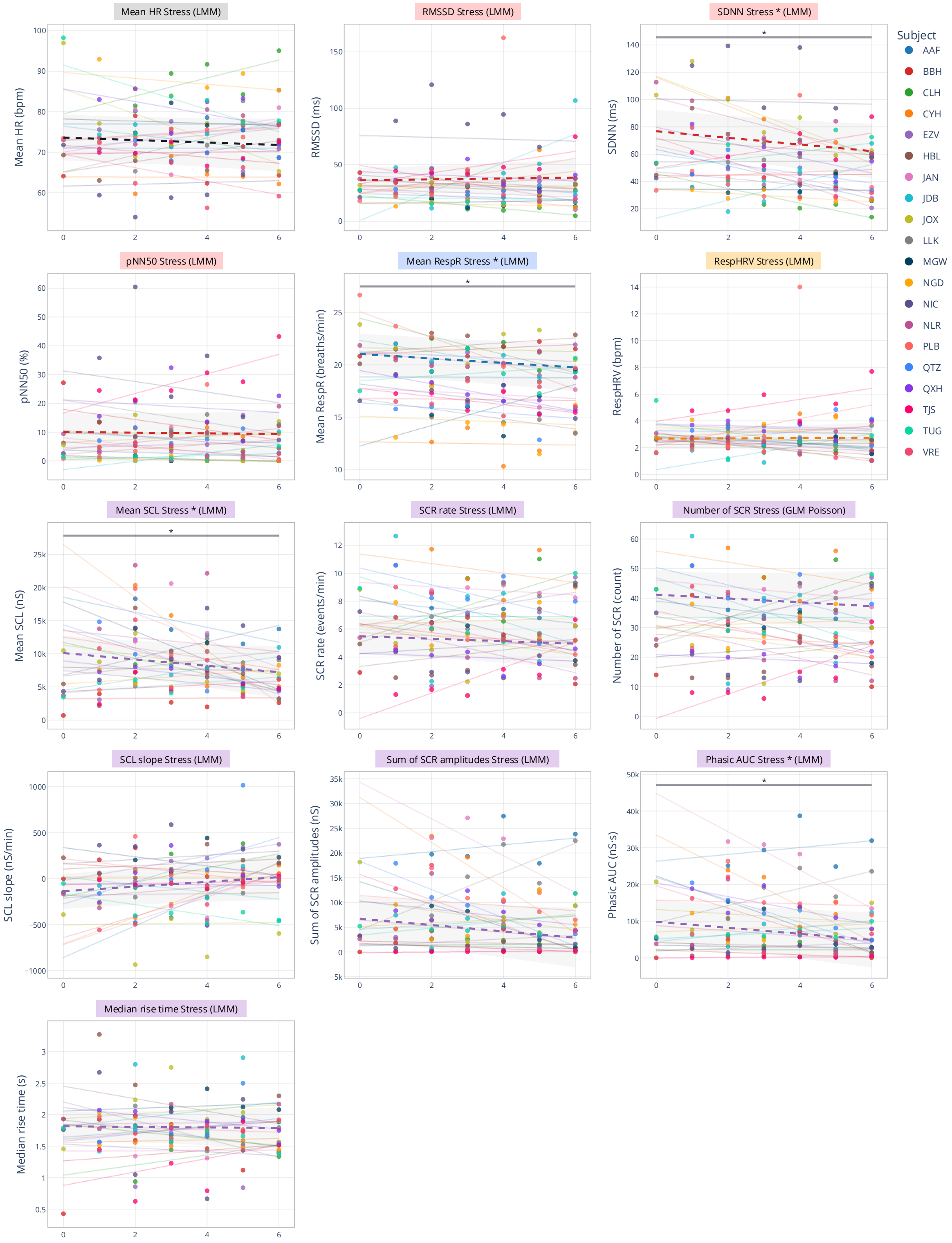


*Figure supp. 2*: **Individual trajectories of physiological responses during the stress condition across sessions.** Dots represent individual observations and thin lines indicate participant-specific trajectories. The thick line represents the fitted group-level session effect, with shaded areas indicating 95% confidence intervals. Panel titles indicate the final statistical model retained for each metric. Statistical significance thresholds were: $*p < 0.05$, $**p < 0.01$, and $***p < 0.001$. Significant decreases across sessions were observed for SDNN, mean respiratory rate, mean skin conductance level, and phasic area under the curve. LMM, linear mixed model; GLM, generalized linear model; HR, heart rate; RMSSD, root mean square of successive differences; SDNN, standard deviation of normal-to-normal intervals; pNN50, percentage of successive normal-to-normal intervals differing by more than 50 ms; RespR, respiratory rate; RespHRV, respiratory heart rate variability; SCL, skin conductance level; SCR, skin conductance response; AUC, area under the curve; bpm, beats per minute; ms, milliseconds; nS, nanoSiemens; s, seconds.

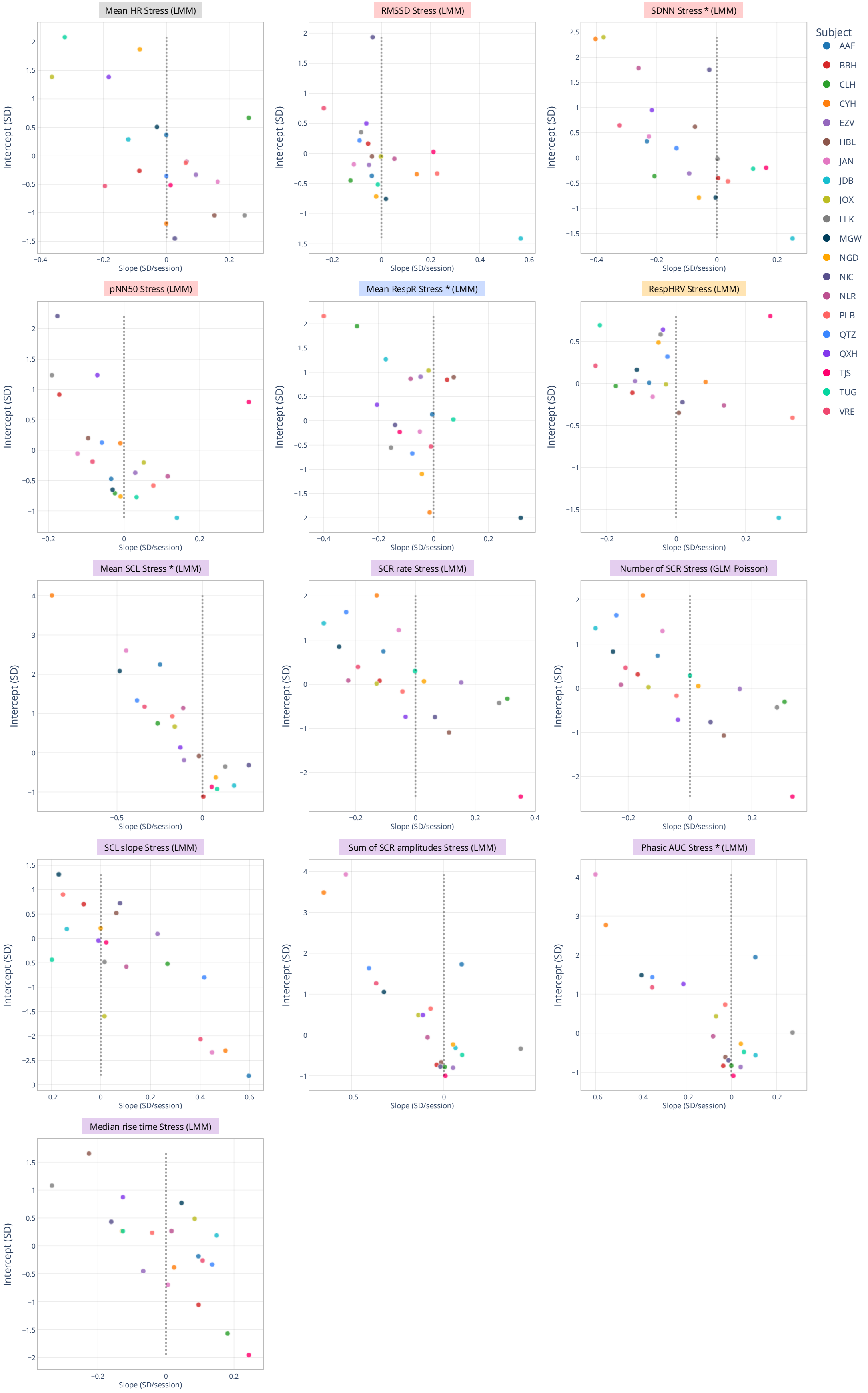


*Figure supp. 3: **Individual intercept–slope plots for physiological metrics during the stress phase.** Each panel shows the descriptive relationship between participant-specific intercepts and slopes estimated across sessions for one physiological metric during the stress phase. Each dot represents one participant, and colors identify participants consistently across panels. The x-axis represents the individual slope, expressed in standard deviations per session (SD/session). Negative values indicate*

*a decrease across sessions, values near zero, stability and positive values, an increase. The y-axis represents the standardized individual intercept (SD), reflecting the participant’s initial level. Vertical dotted lines indicate a slope of zero. Panel titles indicate the final statistical model retained for each metric and asterisks identify metrics showing a significant group-level session effect. Significance level:* $*p < 0.05$*. These plots provide a descriptive visualization of inter-individual variability in both initial levels and longitudinal trajectories across repeated stress exposures. LMM, linear mixed model; GLM, generalized linear model; SD, standard deviation; HR, heart rate; RMSSD, root mean square of successive differences; SDNN, standard deviation of normal-to-normal intervals; pNN50, percentage of successive normal-to-normal intervals differing by more than 50 ms; RespR, respiratory rate; RespHRV, respiratory heart rate variability; SCL, skin conductance level; SCR, skin conductance response; AUC, area under the curve.*

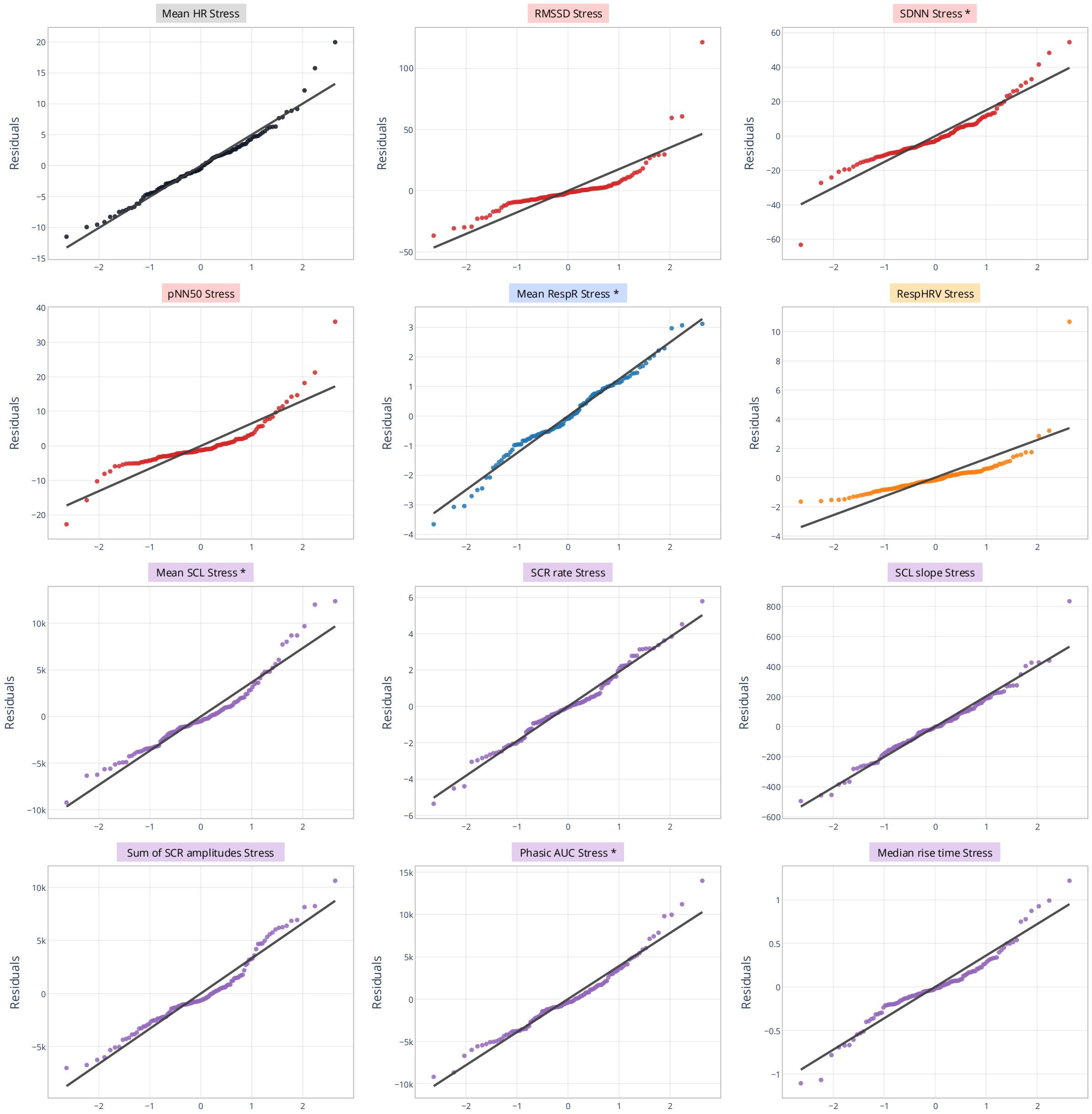



*Figure supp. 4*: **Quantile–quantile (Q–Q) plots of residuals from linear mixed models during the stress condition.** Points represent empirical residual quantiles plotted against theoretical quantiles from a normal distribution. The diagonal reference line indicates the expected relationship under normality. Q–Q plots are shown for all cardiac, respiratory, respiratory heart rate variability and electrodermal metrics analyzed using linear mixed models. Asterisks in panel titles identify metrics showing a significant session effect. Significance level: $*p < .05$. HR, heart rate; RMSSD, root mean square of successive differences; SDNN, standard deviation of normal-to-normal intervals; pNN50, percentage of successive normal-to-normal intervals differing by more than 50 ms; RespR, respiratory rate; RespHRV, respiratory heart rate variability; SCL, skin conductance level; SCR, skin conductance response; AUC, area under the curve.

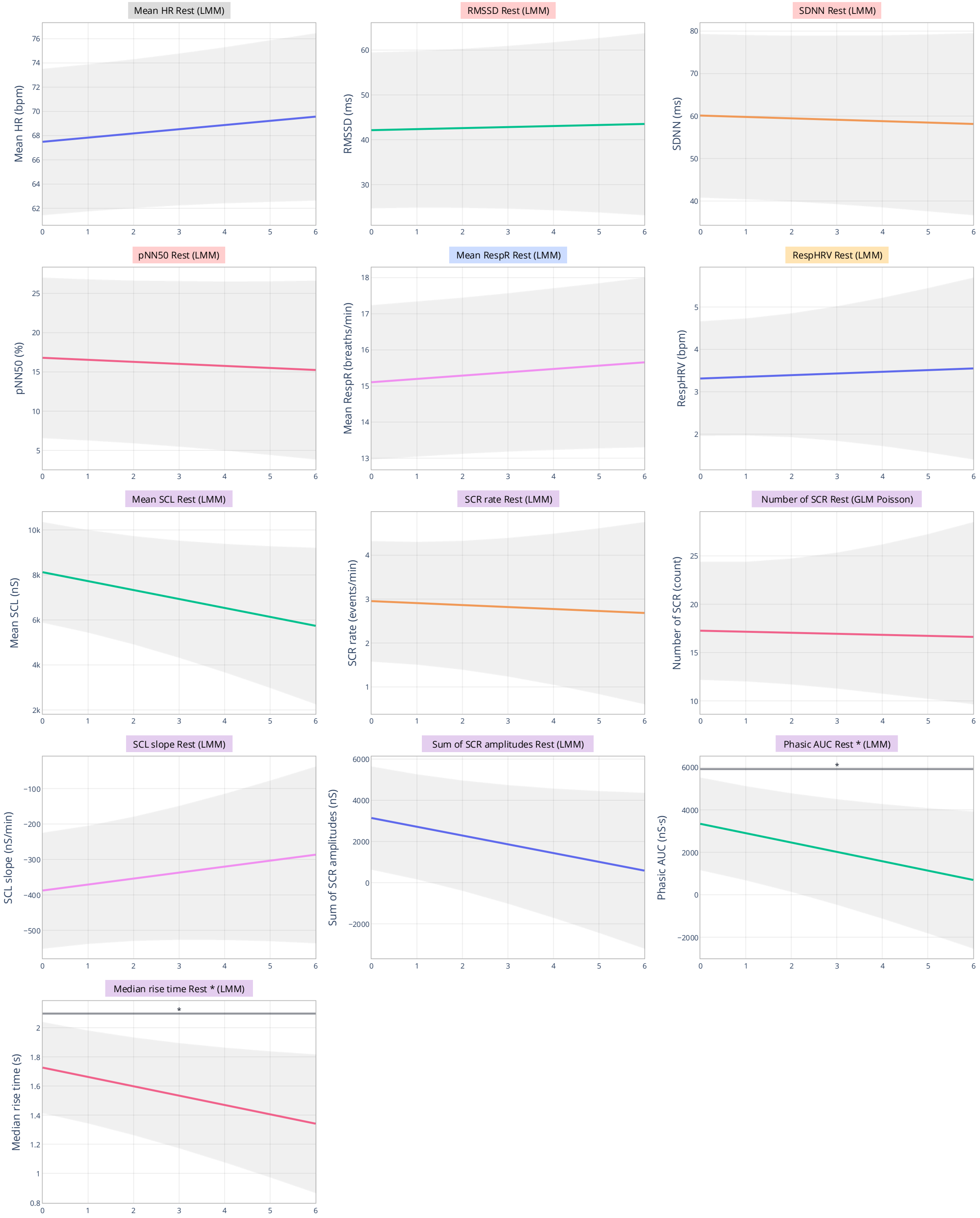


*Figure supp. 5*: **Changes during the rest phase across sessions.** Each panel shows the estimated session effect for one physiological metric during rest. Lines represent model-estimated values and shaded areas represent 95% confidence intervals. Panel titles indicate the final statistical model retained for each metric. Statistical significance thresholds were: *$p < 0.05$, **$p < 0.01$, and ***$p < 0.001$. Significant decreases across sessions were observed for phasic area under the curve and median rise time. No significant increase in physiological activity consistent with anticipatory activation was observed across repeated exposures. LMM, linear mixed model; GLM, generalized linear model; HR, heart rate; RMSSD, root mean square of successive differences; SDNN, standard deviation of normal-to-normal intervals; pNN50, percentage of successive normal-to-normal intervals differing by more than 50 ms; RespR, respiratory rate; RespHRV, respiratory heart rate variability; SCL, skin conductance level; SCR, skin conductance response; AUC, area under the curve; bpm, beats per minute; ms, milliseconds; nS, nanoSiemens; s, seconds.

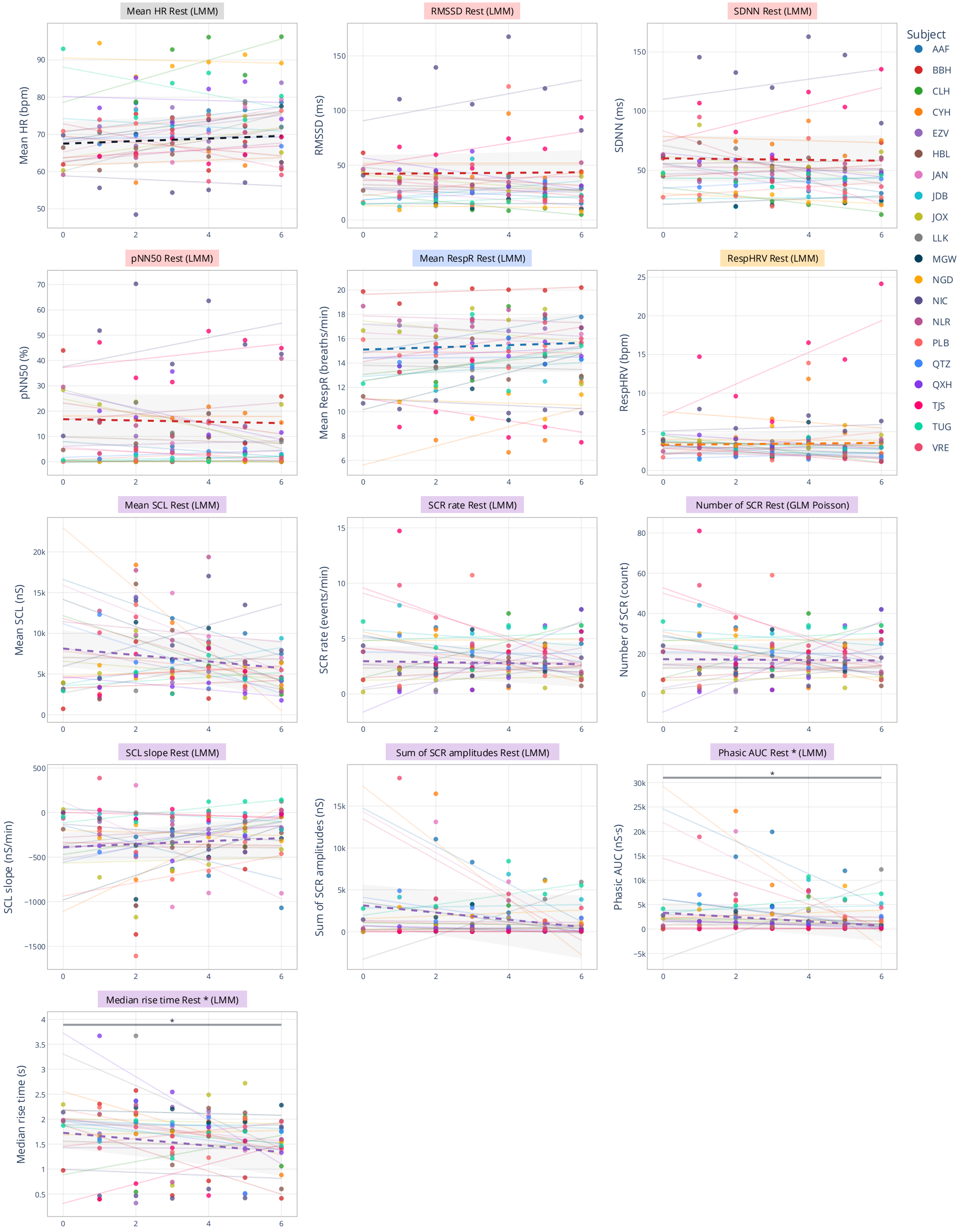


*Figure supp. 6*: **Individual trajectories of physiological responses during the rest condition across sessions.** Dots represent individual observations and thin lines indicate participant-specific trajectories. The thick dashed line represents the fitted group-level session effect, with shaded areas indicating 95% confidence intervals. Panel titles indicate the final statistical model retained for each metric. Statistical significance thresholds were: $*p < 0.05$, $**p < 0.01$, and $***p < 0.001$. Significant decreases across sessions were observed for phasic area under the curve and median rise time. No significant increase in physiological activity consistent with anticipatory activation was observed across repeated exposures. LMM, linear mixed model; GLM, generalized linear model; HR, heart rate; RMSSD, root mean square of successive differences; SDNN, standard deviation of normal-to-normal intervals; pNN50, percentage of successive normal-to-normal intervals differing by more than 50 ms; RespR, respiratory rate; RespHRV, respiratory heart rate variability; SCL, skin conductance level; SCR, skin conductance response; AUC, area under the curve; bpm, beats per minute; ms, milliseconds; nS, nanoSiemens; s, seconds.

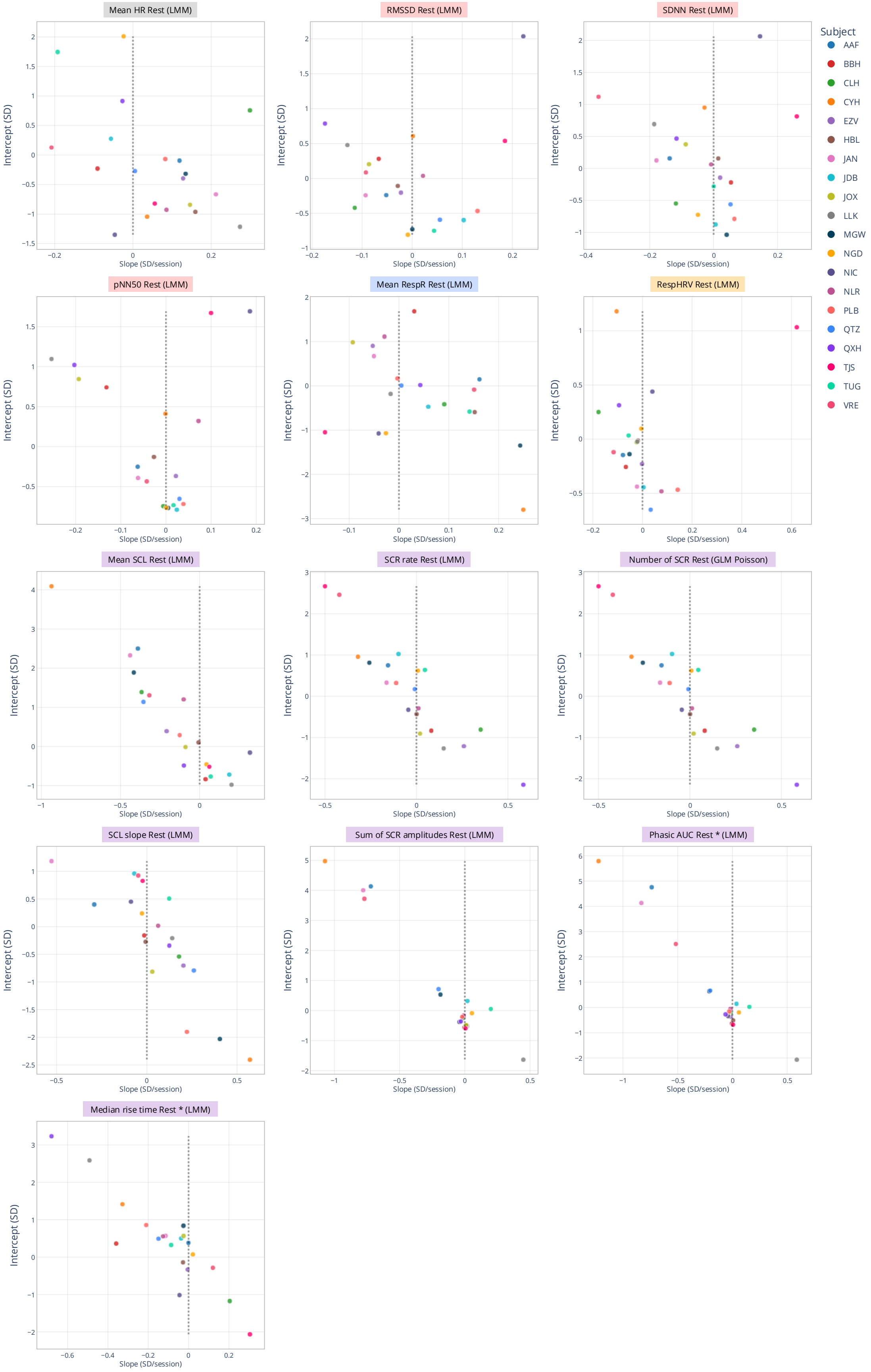



:

*Figure supp. 7: **Individual intercept–slope plots for physiological metrics during the rest phase.** Each panel shows the descriptive relationship between participant-specific intercepts and slopes estimated across sessions for one physiological metric during the rest phase. Each dot represents one participant, and colors identify participants consistently across panels. The x-axis represents the individual slope, expressed in standard deviations per session (SD/session). Negative values indicate* *a decrease across sessions, values near zero, stability and positive values, an increase. The y-axis represents the standardized individual intercept (SD), reflecting the participant’s initial level. Vertical dotted lines indicate a slope of zero. Panel titles indicate the final statistical model retained for each metric, and asterisks identify metrics showing a significant group-level session effect. Significance level:* $*p < 0.05$. *These plots provide a descriptive visualization of inter-individual variability in both initial levels and longitudinal trajectories across repeated Rest periods. LMM, linear mixed model; GLM, generalized linear model; SD, standard deviation; HR, heart rate; RMSSD, root mean square of successive differences; SDNN, standard deviation of normal-to-normal intervals; pNN50, percentage of successive normal-to-normal intervals differing by more than 50 ms; RespR, respiratory rate; RespHRV, respiratory heart rate variability; SCL, skin conductance level; SCR, skin conductance response; AUC, area under the curve.*

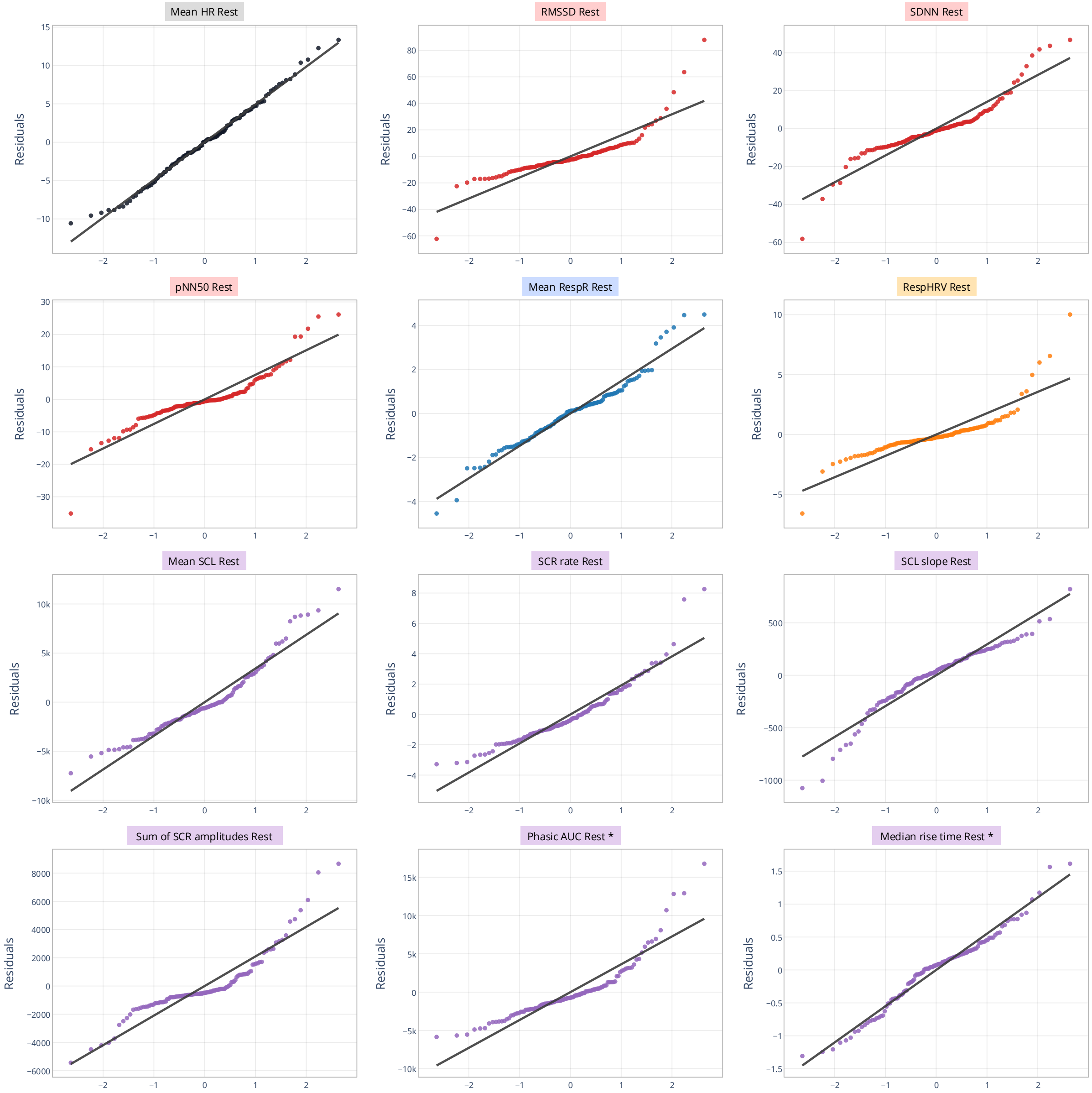


*Figure supp. 8*: **Quantile–quantile (Q–Q) plots of residuals from linear mixed models during the rest condition.** Points represent empirical residual quantiles plotted against theoretical quantiles from a normal distribution. The diagonal reference line indicates the expected relationship under normality. Q–Q plots are shown for all cardiac, respiratory, respiratory heart rate variability and electrodermal metrics analyzed using linear mixed models. Asterisks in panel titles identify metrics showing a significant session effect. Significance level: $p < .05$. HR, heart rate; RMSSD, root mean square of successive differences; SDNN, standard deviation of normal-to-normal intervals; pNN50, percentage of successive normal-to-normal intervals differing by more than 50 ms; RespR, respiratory rate; RespHRV, respiratory heart rate variability; SCL, skin conductance level; SCR, skin conductance response; AUC, area under the curve.
